# Perceptual manifolds capture distinct mechanisms for attentional deployment and contrast enhancement

**DOI:** 10.64898/2026.11.28.769849

**Authors:** Peter Neri

## Abstract

When an object is attended, its characteristics are enhanced: for example, its apparent contrast increases. This phenomenological observation suggests that visual attention and contrast perception may share common perceptual mechanisms. We performed experiments in which these two phenomena are independently manipulated within the same experimental paradigm. Our results confirm previous findings: at the zeroth order of characterization (measurements of performance and reliability), the two phenomena behave in similar manner (more contrast/attention leads to better performance); at the first order of characterization (measurements of linear filtering processes), they again behave in similar fashion (more contrast/attention leads to higher gain). However, when examined at the second order of characterization (measurements of nonlinear processes), these phenomena behave in qualitatively different manners (more attention increases gain, while more contrast decreases gain). The observed differences are captured by a computational model in which visual stimuli are mapped to a perceptual surface, and the process of selecting a target is dictated by distance measurements on said surface. Within this framework, contrast manipulations vary the curvature of the surface, while attentional deployment modulates the degree of noisiness associated with traveling across the surface. Our results therefore point to two distinct mechanisms underlying attentional deployment and contrast perception: if we conceptualize perceptual decisions as agents exploring high-dimensional sensory representations, varying stimulus contrast alters the geometry of such representations, while attending to a stimulus increases the precision with which perceptual agents can track shortest paths across the representation.

## INTRODUCTION

Visual attention has been under intense scrutiny for over a century [19]. Although we still lack a comprehensive account of its wide-ranging perceptual effects, some progress has been made in specific areas, such as the impact of spatial attention on the perceived contrast of simple image elements. It has been proposed, for example, that paying attention to the spatial region occupied by a localized visual stimulus changes its appearance in ways that are similar to those effected by increasing stimulus contrast [7, 47], and that similar mechanisms may therefore underlie visual attention and contrast perception [21, 31]. For example, divisive normalization is a canonical computation [5] that has been proposed to underlie both contrast processing [58] and attentional deployment [52].

We focus here on perception in its behavioral connotation, because attention is an eminently behavioral phenomenon: it is not defined for a system that is not behaving. At the level of perceptual behavior, there are three lines of evidence supporting the notion that spatial attention and contrast perception share important similarities: first, attention changes stimulus appearance in a manner consistent with contrast enhancement [7]; second, performance in a task referred to a spatially localized stimulus generally improves when attention is deployed to stimulus location [26], and it similarly improves when stimulus contrast is increased; third, the linear perceptual filter underlying elementary visual discrimination tasks undergoes similar changes when attention is deployed and when stimulus contrast is increased: filter amplitude increases [25, 48, 14], mirroring attention-mediated and contrast-mediated gain boosts in visually-responsive cortical neurons [31].

In this study, we present results from an extensive psychophysical characterization of spatial attention and contrast perception in which these two phenomena are varied simultaneously and independently within a common experimental paradigm. The depth of characterization afforded by our measurements not only allows us to confirm previous findings relating to performance and linear filtering (as summarized above), but also supports an additional degree of inspection that has never been achieved in previous work. At this level of inspection, which extends to the nonlinear (in addition to the linear) component of the perceptual filter [45, 36, 38], we are able to expose evident qualitative discrepancies between the operations of spatial attention and contrast perception: the amplitude of the nonlinear component increases with increasing attention, but remains unaffected or decreases with increasing contrast [42]. We interpret these effects as reflecting different aspects of a geometrical model of the underlying perceptual process [44], thus providing a novel view of how spatial attention and stimulus contrast complement each other within a unified conceptual framework.

## METHODS AND MATERIALS

### Data mass

We collected a total of 205100 trials from 10 naive observers. Prior to data collection, we set a goal for exclusion of 10K trials minimum per observer. All observers achieved this figure, with a min–max range across observers of 10.5K–38.7K (median 16K). Of the above total, 15% consisted of double-passed trials for internal noise estimation. On 13% of the trials, observers produced an invalid response. Invalid response trials (see below for definition) were eliminated from the analyses reported here, however we verified that their inclusion (using the subsequently produced valid response) does not substantially change the nature of our conclusions, albeit resulting in noisier measurements. We collected an additional 33K trials from five observers for the exogenous protocol (see SI, **Figures S1**–**S2**, and insets to **Figure 1L–M**), and an additional 21K trials from three observers for the eye-tracking protocol (see SI, **Figure S4**). We also re-analyzed 644K trials from 28 observers who participated in three published studies [37, 48, 42] from our laboratory (see SI). Collectively, this study presents results from *>*900K trials. All procedures received ethics approval under CPP protocol 2022-A00963-40.

**Figure 1.**
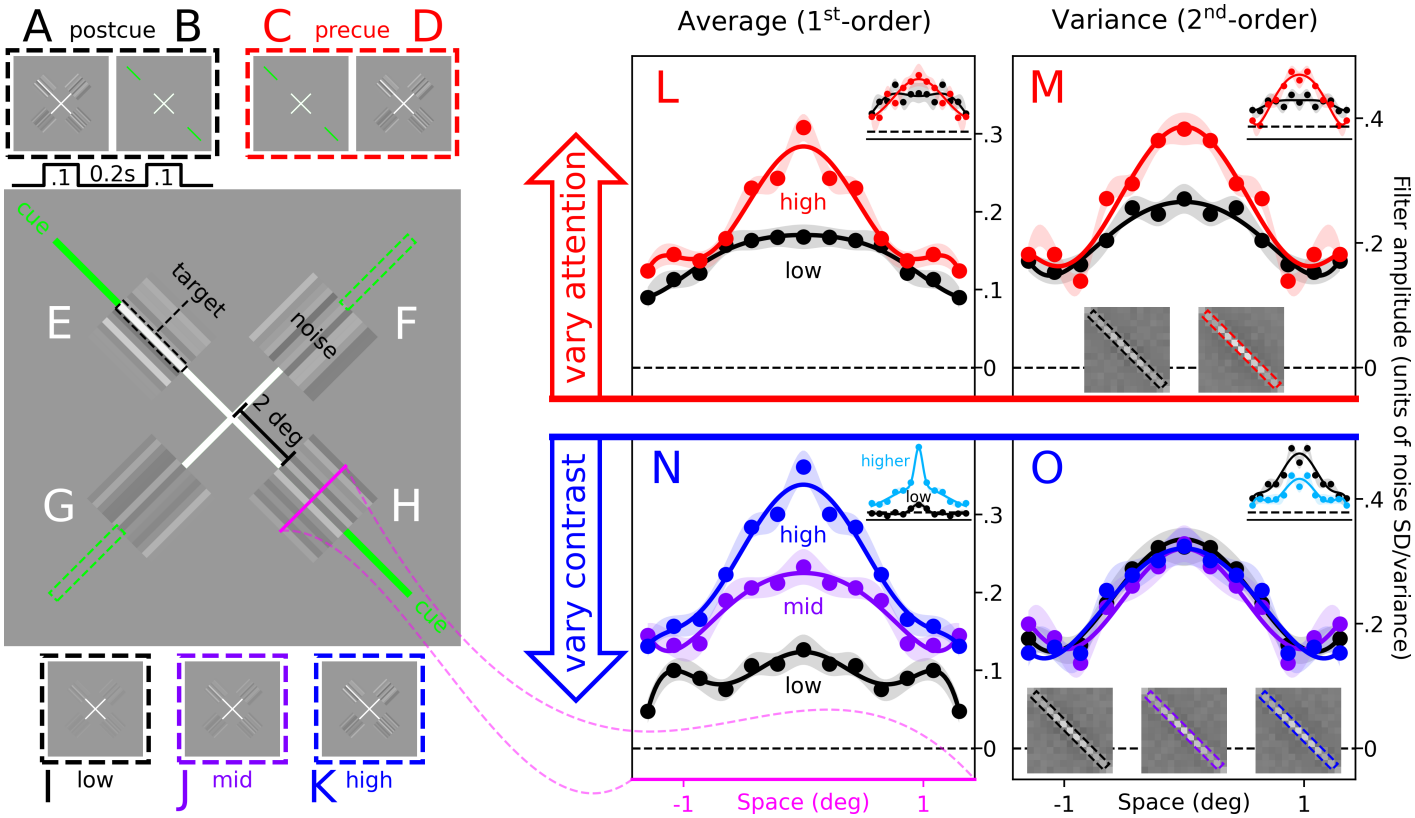
Second-order amplitude scales with attention (M) but not with contrast (O). Observers were cued (green bars) to two (**E**,**H**) out of four noisy patches (**E**–**H**), and were asked to determine which cued patch contained a bright target bar (indicated by black dashed outline in **E**). Cues could appear at either **E**,**H** (as in this example) or at **F**,**G** (green dashed outlines) either before (**C**,**D**) or after (**A**,**B**) the patch array (precue vs postcue, respectively), while array contrast was manipulated over 1%, 2%, and 4% (**I**–**K**). Input noise was reverse correlated against human responses to derive first-order perceptual filters (**L**,**N**) via averaging, and second-order filters (**M**,**O**) via covariance computation (main traces show variance, surface insets show covariance), shown here for SNR=0. When attention is increased (from postcue to precue), filter amplitude is increased (compare red vs black traces in **L**,**M**). When contrast is increased, first-order amplitude is increased (blue vs black traces in **N**), but no such effect is observed for second-order amplitude (**O**), which decreases for larger contrast transitions (1% to 8%, black to cyan traces in top-right inset to **O**, data from [42] pooled across SNRs). Insets to **L**,**M** show data from modified protocol targeting exogenous capture (**Figures S1**–**S2**). Shaded regions in **L**–**O** show ±1 SEM, smooth lines show spline (or difference-of-Gaussians when closer to data) fits.

**Figure 2.**
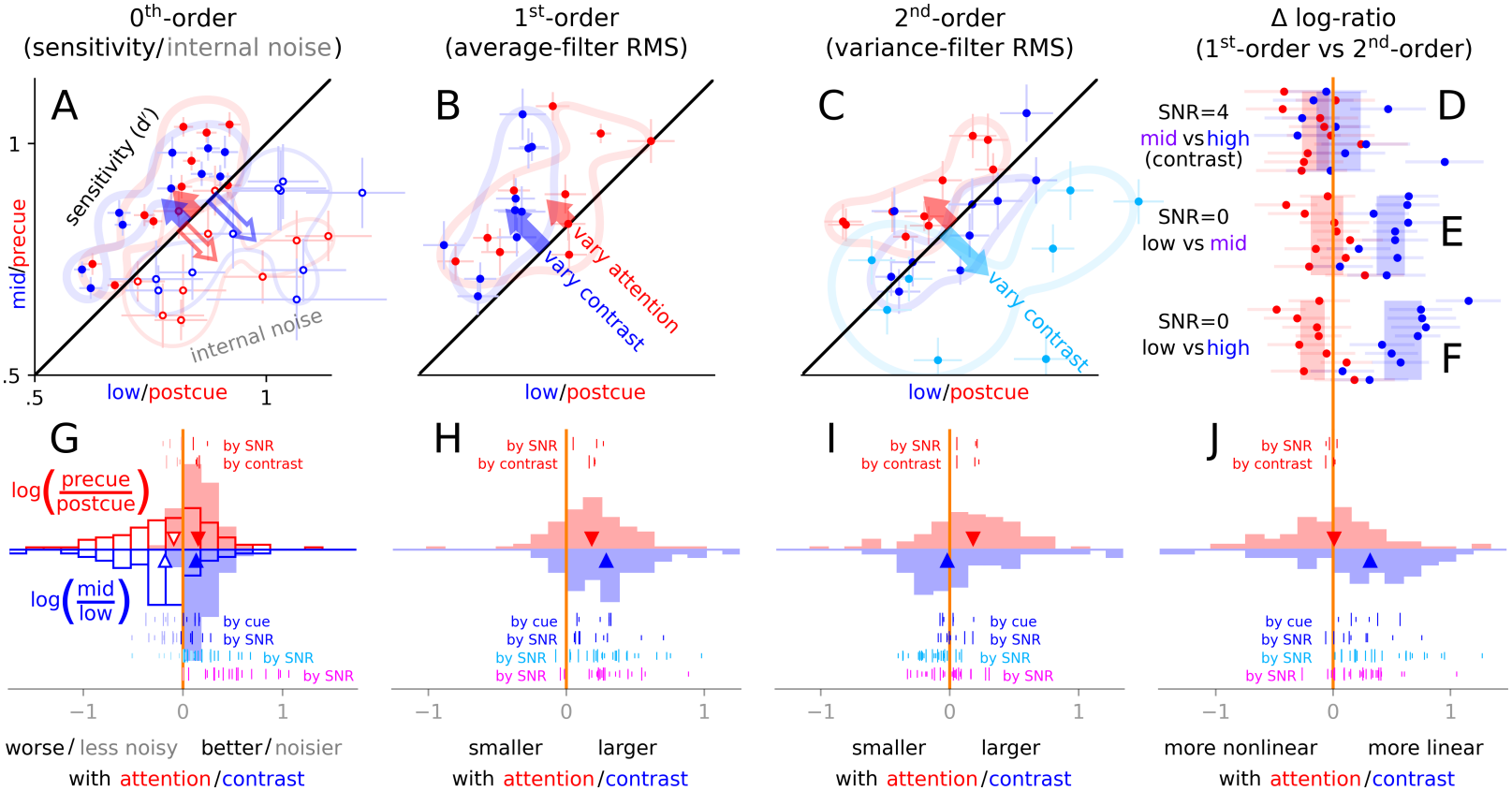
Different orders of characterization for human behavior. At zeroth-order (**A**), sensitivity (solid symbols) and internal noise (open) are plotted for low-contrast/postcue trials (x axis) versus mid-contrast/precue trials (y axis). Different data points refer to different observers. Arrows point to median values across observers for contrast (blue) and attentional (red) manipulations. At first-order (**B**) and second-order (**C**), corresponding filter amplitude is plotted as RMS across traces like those in **Figure 1L–O**. Metric shifts away from equality (diagonal lines in **A**–**C**) are estimated by taking the log-ratio between y and x values, plotted as distributions in **G**–**I** (open distribution in **G** refers to internal noise). When distribution in **G**–**I** falls to the left/right of orange vertical line (indicating 0), data points in **A**–**C** fall below/above diagonal equality line. Red (top) elements show log-ratio between precue and postcue, blue (bottom) elements show log-ratio between mid and low contrast levels. Vertical segments above/below distributions in **G**–**J** show medians for cue/contrast manipulations in specific SNR/cue/contrast configurations (light-colored elements in **G** refer to internal noise); segment size scales with different levels of indicated factor. **J** plots difference between values in **H** and those in **I. D**–**F** show values in **J** for specific SNR/contrast configurations (different panels) across observers (different data points within each panel). Error bars in **A**–**F** show *±*1 SEM. Contours in **A**–**C** reflect data spread using an automated smoothing/thresholding procedure and are intended for visualization only. Triangle symbols in **G**–**J** point to medians over histograms (open for internal noise). Shaded regions in **D**–**F** indicate two central quartiles across data points. Magenta/cyan elements in **C**,**G**–**J** plot results from a previous study [42] for fovea/periphery (see also insets to **Figure 1N,O**).

### Stimuli and task

The stimulus consisted of four square patches placed at an eccentricity of 2 deg (distance between fixation and nearest edge of patch) along the diagonal axes (**Figure 1E–H**) around a blue central fixation cross (colors adopted in **Figure 1** for cues and fixation cross were selected for clarity of exposition, but do not reflect those used in the experiments). Each patch measured 2.4 deg *×* 2.4 deg (at the adopted viewing distance of 57 cm) and consisted of 13 bars oriented along the diagonal direction pointing to fixation. Each bar was independently assigned a random luminance value (noise) from a Gaussian distribution with mean of 20 cd/m^2^ (background luminance) and standard deviation *σ*_*N*_ of 0.2, 0.4, or 0.8 cd/mm^2^. We refer to these three *σ*_*N*_ values as contrast levels of 1%, 2%, and 4% (effectively expressing *σ*_*N*_ as a percentage of background luminance). Identical bit resolution across contrast levels was achieved using a CRT display (Iiyama Vision Master Pro 510) controlled by ViSaGe hardware (Cambridge Research Systems Ltd). One of the four patches was randomly selected as “target” patch. In the target patch, the luminance of the central bar was increased by 0, 2*σ*_*N*_, or 4*σ*_*N*_ (see example in **Figure 1E**), corresponding to SNR values of 0, 2, or 4, respectively. The contrast/SNR levels adopted on any given trial were selected randomly. The stimulus lasted 100 ms and was either preceded or followed by a spatial cue. We refer to trials on which the stimulus was preceded by the cue as “precue,” and to the other trials as “postcue.” The cueing configuration (whether precue or postcue) adopted on any given trial was selected randomly. The fixation cross was present at all times. On precue trials, the cue appeared for 100 ms, was followed by a blank screen for 200 ms, the stimulus then appeared for 100 ms. On postcue trials, the order of these three phases was reversed. The cue consisted of two blue peripheral segments that clearly indicated two of the four patches as candidate selections for the observer, aligned with the central bar to reduce spatial uncertainty about target position (see example green bars in **Figure 1E,H**). The cues were always on opposite sides of fixation: either at top-left and bottom-right (as shown by example green bars in **Figure 1E,H**), or at top-right and bottom-left (regions indicated by green dashed outlines in **Figure 1F,G**). Observers were asked to select which of the two candidate patches was the target patch by pressing one of four buttons corresponding to the four patch array. If they pressed a button corresponding to a candidate (cued) patch, this was considered a “valid” response, otherwise it was considered “invalid.” Following an invalid button press, the computer waited for the observer to produce a valid button press. Following a valid button press, the fixation cross turned green (red) if the response was correct (incorrect), and the next trial was initiated after a delay of 200 ms. When SNR=0, feedback was returned randomly.

### Perceptual filter computation

Based on the response generated by the observer, each of the two cued noise fields presented on any given trial can be categorized as **n**_*q,z*_, where *q* indicates absence/presence of the bar to-be-detected (*q*=0 for **Figure 1H**, *q*=1 for **Figure 1E**), and *z* indicates a correct (*z*=1) or an incorrect response (*z*=0). Values in **n** are expressed in units of *σ*_*N*_ (see ordinate labels in **Figures 1,3**) to factor out contrast-dependent stimulus scaling. Following established practice [1], the first-order perceptual filter is simply computed as **h**=∑_*q,z*_(2*δ*_*q,z*_ *−* 1)avg[**n**_*q,z*_] where *δ*_*q,z*_ is Kronecker *δ* (=0 for *q*≠*z* and =1 for *q*=*z*) and avg[] is average across trials of the indexed type. The second-order perceptual filter is computed in similar manner with the averaging operation avg[] replaced by covariance cov[] [36]: **H**=∑_*q,z*_(2*δ*_*q,z*_*−*1)cov[**n**_*q,z*_].

### Scalar metrics

#### Zeroth-order (sensitivity and internal noise)

Sensitivity (in the form of d^*′*^) and internal noise were computed as prescribed by signal detection theory (SDT) [16]. Sensitivity was only computed from trials on which stimulus SNR*>*0. Internal noise was estimated using the double-pass procedure [3, 1]. Readers are referred to the extensive literature that documents these approaches [35].

#### First-order and second-order filter amplitude

We obtained scalar estimates of perceptual filter amplitude by measuring root-mean-square (RMS) across vector **h** (first-order) or the diagonal (variance) region of matrix **H** (second-order). Our conclusions remain unaffected when computing RMS across the entire matrix **H**, however second-order estimates outside the diagonal region are often estimated poorly when using relatively few trials from individual observers. To avoid the inclusion of excessive measurement noise into metric estimates, we restrict our analysis to the variance component.

### Modeling

#### Geometrical model

We implemented our geometrical framework in Python, and computed geodesic distances by incorporating the pygeodesic library into our software pipeline. Each of the two relevant patches in any given stimulus is encoded by a 13-element vector (each element recording the intensity value of a constituent bar), which was linearly projected to a 2-element vector via a pair of front-end filters (**Figure 3B–C**). We refer to the 2-element vector obtained from the target-present patch as **s**, and to the 2-element vector returned by the target-absent patch as 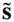. The 2-element vector was then mapped to a 2D surface that could take any pre-defined shape within an embedding 3D volume. For the simulations shown here, the surface was a 2D Gaussian bump centred at the origin (**Figure 3D**) with height values of 1/0.7/0.5/0.25 for low/middle/high/higher contrasts (black/purple/blue/cyan in **Figure 3G,H**), expressed in units of half-width-at-half-height (HWHH). The model measured the distance between **s** (black dot in **Figure 3D**) and the mapped position of a 2-element vector 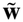 (green dot in **Figure 3D**) representing the memory template associated with the noiseless target-present stimulus, having coordinates 4.4/2.2 (in units of HWHH as above) along orange/magenta axes; we refer to this distance as *D*(**s, w**). The same measurement procedure was then repeated with respect to the mapped position of the 2-element vector 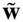 representing the memory template associated with the noiseless target-absent patch (open circles in **Figure 3D**), to obtain *D*(**s**, 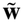). Similar measurements were carried out for 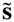 to obtain *D*(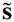, **w**) and 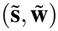 . Each distance measurement was added to a random value from an exponential distribution with mean equal to the measured distance scaled by *α* (intensity of internal noise), where *α*=0.5 in the low attention (postcue) condition, and *α*=0.08 in the high attention (precue) condition. The model then selected the patch associated with **s** as target (correct response) if *D*(**s, w**) − *D*(**s**, 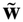) was smaller than 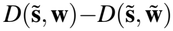 (target-present vector relatively closer to target-present template), otherwise it selected 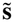 as target (incorrect response). The resulting binary response was analyzed using identical procedures to those adopted for human responses.

**Figure 3.**
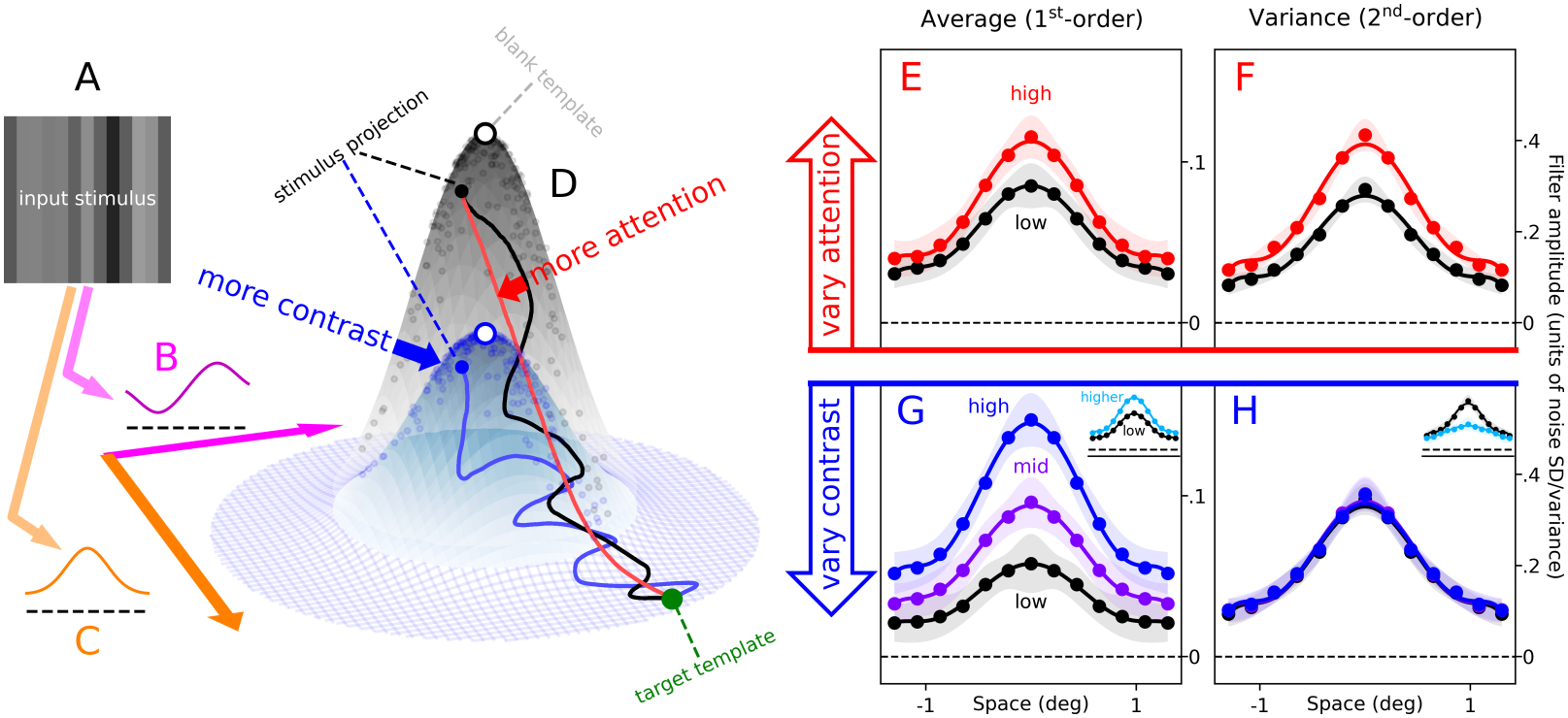
Perception as geometrical construct. Input stimuli (**A**) are mapped via linear projectors (**B**,**C**) to different points within black/blue perceptual surfaces (**D**) corresponding to low/high contrast levels. Distances are measured along geodesics (red path in **D**) running between stimulus projection (black/blue points) and memory template for target-to-be-detected (green point). When attention is poor, geodesic paths are not tracked accurately (black/blue windy path). This model produces binary judgments regarding target presence/absence that mirror human judgments, and can be used to compute equivalent first-order/second-order descriptors (**E**–**H**, compare with human counterparts in **Figure 1L–O**). Shaded regions in **E**–**H** show *±* 1 SD across simulations. See Methods for details on model design/implementation.

#### Circuit models

We implemented the model developed in [20] by adapting the Matlab code made publicly available by the authors. This model was parameterized to the specifications of our stimuli, and applied separately to the two patches. Model responses were pooled from relevant orientation and spatial frequency bands to produce two scalar values, one for each patch. The model selected the patch associated with the larger value. We verified that the model performed the task sensibly (perfect accuracy for noiseless inputs, gradually lower performance for increasingly noisier stimuli). We simulated the application of attention by turning on the attentional flag in the code, which produced a focused attentional field centered on the processed patch. This manipulation produced the expected increase in performance, however reverse correlation analysis of the generated binary responses returned several filter characteristics that aligned poorly with the human counterparts.

We also implemented variants of a previous circuit model developed by our laboratory to capture contrast perception [42]. Because this model did not address the role of attention, we incorporated this element by manipulating different stages in the model, such as the intensity of the internal noise component or the contribution of the gain-control module. Some variants of the model were able to capture some experimental features, however we were unable to identify a parameterization that captured the entirety of the effects reported here. Furthermore, we tested vanilla implementations of canonical models such as divisive normalization [5] and PTM [27]. These models produce perceptual filters that are incompatible with those measured experimentally in this study (see SI, in particular **Figures S5**–**S6**).

### Data-driven surface reconstruction

We assume that the metric tensor estimate reflected by **H** can be expressed by a rank-2 component matrix in stimulus-aligned charts (see related dimensionality reduction approaches in manifold learning [49]), and that the associated eigenvectors are fixed across experimental conditions (different contrast/attentional levels). We further assume that the perceptual process operates in accordance with the distance rule outlined above. We can then express the Z-scored probability of producing a correct response as a function of 2D stimulus projections onto the eigenvectors. We estimate the eigenvectors associated with the metric via eigen-decomposition of the experimentally measured **H** matrix computed across all experimental conditions. We project all stimuli used for a given experimental condition (e.g. low contrast) onto those eigenvectors, bin the projected values, and compute the Z-scored probability of a correct response directly from the human binary choices produced during trials that fall within a given bin. The resulting 2D surface (probability as a function of the two projected values) is plotted in **Figure 4** (z axis has been inverted to ease visualization of surface curvature). Readers are referred to [44] for further details on this procedure.

**Figure 4.**
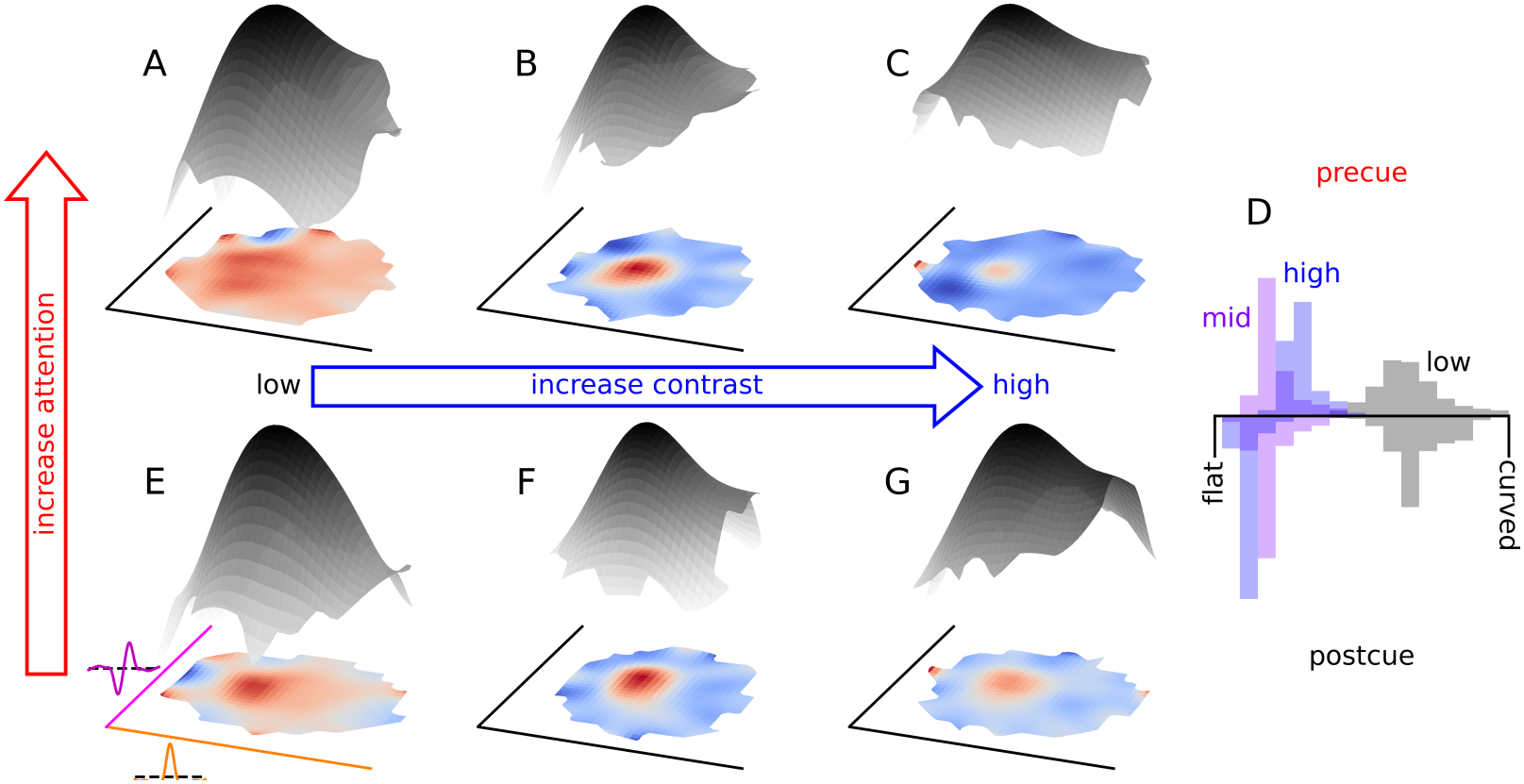
Curvature of reconstructed geometry decreases with contrast, but remains relatively unaffected by attention. Surface in **E** plots scaled probability of classifying a given stimulus as target-present (z axis, increasing downward) as a function of the two values (mapped to magenta/orange axes) associated with that stimulus when projected onto the eigenvectors shown by magenta/orange traces (computed directly from second-order filters like those in insets to **Figure 1M,O**). Heat maps below surface plots show Gaussian curvature (high for red, blue for low); corresponding distributions are plotted in **D** for precue (top histograms) versus postcue (bottom histograms) across different contrast levels (black/purple/blue for low/medium/high; leftmost element corresponds to flat surface with zero curvature). Different surfaces in **A**–**C**,**E**–**G** correspond to different attentional levels (increasing from bottom for postcue to top for precue) and contrast levels (increasing from left to right). See Methods and [44] for details.

## RESULTS

### Spatial attention and contrast perception carry distinct second-order signatures

Observers were asked to perform a simple 2-alternative-forced-choice (2AFC) task: between two noisy patches (**E** versus **H** in **Figure 1**), choose the patch containing a central bright (target) bar (**Figure 1E**). They were presented with four patches on every trial (**Figure 1E–H**), alongside two spatial cues (green elements in **Figure 1E,H**) that indicated the two patches relevant to the task.

To manipulate spatial attention, the two cues were presented either before (precue, **Figure 1C**) or after (postcue, **Figure 1B**) the stimulus. On precue trials, observers were afforded the opportunity to deploy spatial attention to the two relevant patches before they were presented on the screen (high degree of spatial attention to relevant patches). On postcue trials, observers were not afforded this possibility, forcing them to pay attention to all four patches at the time they were presented (low degree of attention to relevant patches).

When attention was high (red elements in **Figure 1**), we measured an increase in the amplitude of both first-order (**Figure 1L**) and second-order (**Figure 1M**) perceptual filters. First-order filters are obtained by computing the average (first-order statistical characteristic) of the classified input noise [1, 33]: they therefore reflect linear aspects of the underlying process (see Methods). Second-order filters are obtained by computing the covariance (second-order statistical characteristic) of the classified input noise [45, 38]: they therefore reflect operations of the underlying mechanism that are not necessarily captured by first-order statistics [36].

Intuitive understanding of these descriptors may be gained by drawing a parallel with Taylor expansion: human behavior can be characterized to different degrees of depth [43], similar to the manner in which a simple function can be approximated to different orders of a Taylor series. This parallel is not entirely accurate, but it does retain a meaningful connection with tools that are routinely used in nonlinear system characterization [2, 30, 55, 43]. More precisely, the broader reverse correlation framework is rooted in the Volterra functional expansion [29, 59, 64], which is a model-free system-identification tool [66]. In that context, perceptual filters can be thought of as generalized Taylor coefficients [6] of a nonlinear map between raw stimulus values and observer behavior [17, 36] (the term perceptual “filter” is therefore arguably ill-suited to this context and may be best replaced by “kernel” [36]; we adopt “filter” here to retain an intuitive connection with prior literature [23, 39]). It must be emphasized, however, that the Volterra/Wiener formalism is neither needed for deriving perceptual filters, nor necessarily desirable for their interpretation: these empirical objects are best treated as descriptive statistics [40], whose measurable differences (such as those in **Figure 1L–O**) are used to reach data-driven conclusions (such as the distinction between attentional deployment and contrast enhancement), and to constrain fully specified computational models that must capture those same differences. That is the approach adopted in this study.

Because they are computed from covariance matrices, full second-order filters are 2D objects (insets to **Figure 1M**); for visualization purposes, however, we focus on the variance (diagonal) component, because it can be readily plotted in the same format as the first-order component (compare **Figure 1M** with **L**) and can be more easily inspected. Furthermore, relevant modulations from our measurements are mostly confined to this region. In **Figure 1** we only show filters derived from trials on which stimulus SNR was 0 (no target was added), because a large body of literature has raised concerns over the interpretation of psychophysical filters derived from target-present noise fields [61, 41] (when plotting/simulating data from [42] we pool across SNRs*>*0 because SNR=0 was not tested in that study); however, we present results for other SNR levels in **Figure 2**.

To manipulate stimulus contrast, we simply varied the overall contrast of the display from low (**Figure 1I**) to medium (**J**) to high (**K**). When stimulus contrast was increased, we measured an increase in the amplitude of the first-order filter (**Figure 1N**), but no change in the amplitude of the corresponding second-order descriptors (**Figure 1O**). The lack of modulation for the second-order descriptor cannot be attributed to insufficient contrast variation: the range of contrasts explored in the experiments (1%–4%) was sufficient to produce a larger change in first-order amplitude than the change produced by the attentional modulation (compare **Figure 1N** with **L**), indicating that the contrast manipulation was stronger than the attentional manipulation (insofar as these two manipulations can be meaningfully compared). If the lack of modulation for the second-order descriptor were due to insufficient magnitude of the contrast manipulation, we would expect no second-order change under the weaker attentional manipulation, contrary to what we observe (compare **Figure 1M** with **O**). These effects are not attributable to noncompliant eye movements (**Figure S4**) or spatial uncertainty (see SI and **Figure S3**).

### Individual-observer analysis using quantitative metrics

To quantify the effects just described in more detailed fashion, we developed a set of simple metrics that capture relevant effects at the level of individual observers. We start with established metrics of performance efficiency/reliability: sensitivity (d^*′*^) and internal noise [16, 3]. Consistent with prior evidence [51, 27, 48], attentional deployment increases sensitivity (solid red dots fall above unity line in **Figure 2A** at p*<*0.005 on paired Wilcoxon test) and decreases internal noise (open red dots fall below unity line at p*<*0.02). Nearly identical effects are produced by a contrast increase from low to medium (blue symbols, p*<*0.002 for both solid and open). At this level of inspection, which we term zeroth-order, attentional manipulations are indistinguishable from contrast manipulations.

**Figure 2A** plots data for the comparison between low and medium contrast levels, but similar effects are obtained when comparing low versus high contrast levels, and medium versus high contrast levels. To visualize the entire range of effects across contrast levels, cueing configuration, and stimulus signal-to-noise ratios (SNR) in **Figure 2G**, we plot distributions of the log-ratio between precue and postcue (red bars) and between higher contrast and lower contrast (blue bars) for both sensitivity (solid bars) and internal noise (open bars). Sensitivity is clearly increased by both attentional and contrast manipulations (solid red/blue distributions are shifted to the right of the orange vertical line indicating 0 at p*<*10^*−*7^/p*<*10^*−*9^), and internal noise is decreased by the two manipulations (open red/blue distributions are shifted to the left of the orange vertical line at p*<*0.01/p*<*0.002; this effect is less clear because internal noise estimates are more indirect, and therefore less reliable, than sensitivity estimates [3, 35]). These results are stable across SNR/cueing/contrast manipulations (short vertical segments plot medians for specific data subsets), largely consistent with those previously reported by our laboratory for contrast manipulations [42] (cyan/magenta elements).

To quantify coarse changes at the level of first-order descriptors, we plot their root-mean-square (RMS) amplitude in **Figure 2B,H** using the same conventions adopted for sensitivity in **Figure 2A,G**. Similar to sensitivity, first-order RMS amplitude increases with both attention and contrast manipulations (red/blue data points fall above the diagonal unity line in **Figure 2B** at p*<*0.01/p*<*0.002, red/blue distributions are shifted to the right of the orange vertical line in **Figure 2H** at p*<*10^*−*7^/p*<*10^*−*8^), consistent with our qualitative inspection of first-order descriptors in **Figure 1L,N**.

Second-order RMS amplitude (**Figure 2C**) increases under the attentional manipulation (red data points fall above diagonal unity line at p*<*0.002), but this effect is absent for contrast manipulations (p=0.69): if anything, second-order RMS amplitude shows a tendency towards decreasing with contrast increase (blue data points tend to fall below the unity line), which is opposite to the effect of attentional deployment. Although this decrease is not evident for the contrast range examined in this study, which produces overall no change in second-order amplitude (blue segments in **Figure 2I** fall to both sides of the orange vertical line), our previous study [42] exploring a wider contrast range (between 1% and 8%) was able to expose it more clearly (cyan data points fall below the unity line in **Figure 2C** at p*<*0.04, log-ratio distribution is shifted to negative values at p*<*0.01, cyan segments mostly fall to the left of the orange vertical line in **Figure 2I**). In other words, the effect of contrast manipulations on second-order descriptors is either absent or in the opposite direction to that produced by attentional manipulations (depending on the contrast range under examination), but never in the same direction.

It is well known that the amplitude of both first-order and second-order descriptors is impacted by internal noise [1, 36]: the noisier the observer, the lower the amplitude. This effect is intuitively obvious: first-order and second-order descriptors reflect the coupling between input noise and output response [33]; when internal noise is larger, input and output are less reliably coupled, leading to reduced amplitude of both descriptors, much as we observed in **Figure 1L,M**. Based on this consideration, we can tentatively interpret the effect of attentional deployment as producing a decrease in internal noise (where deployment may be instantiated either exogenously or endogenously, and directed to either space or features, although further mechanisms may contribute to these different forms of attention to varying extents; see SI, insets to **Figure 1L–M, Figure S2**, and **Figure S3B**–**C**,**I**–**L**). Is there any additional effect at play? To isolate effects that are not immediately attributable to a change in internal noise, we take the difference between first-order and second-order log-ratios (**Figure 2H** and **Figure 2I**, respectively): the resulting Δlog-ratio metric, which factors out the impact of internal noise, is centered around 0 for the attentional manipulation (red distribution in **Figure 2J**, p=0.59; see also **Figure S2D**), indicating little to no contribution from other factors besides internal noise (this statement only applies to exogenous spatial attention and may not generalize to feature-based/endogenous attention, see **Figure S3L**); however, it is clearly larger than 0 for contrast enhancement (blue distribution, p*<*0.0003), indicating that other factors are at play for this manipulation. The differential effect of the two manipulations is most evident at low SNR and for relatively low contrast levels (red and blue data clusters are well separated in **Figure 2E,F**).

An alternative description of the results in **Figure 2J** involves the notion of linearity in the sense of system compliance with the linear-nonlinear model (or template-matcher), which is often used as a normative reference for interpreting perceptual filters [1, 33]. Overall, our results are incompatible with this modeling framework (which dictates, among other predictions, that the second-order perceptual filters in **Figure 1M,O** should be featureless [36], see **Figure S5B**,**D**); however, it can be informative to gauge the extent of this incompatibility (as in normative comparisons with ideal observers [16]) and its dependence on attention/contrast. Positive values of the Δlog-ratio metric (increase in first-order *>* increase in second-order amplitude) indicate a shift towards behavior that is more compliant with the LN model (greater emphasis on first-order component), while negative values of this metric indicate a shift in the opposite direction. Under this description, the system increasingly operates in the manner of a template-matcher at higher contrast levels [42], but shows no qualitative change as a function of attentional deployment: the latter factor reduces internal noise [27] but does not change the nature of the perceptual operation.

#### Geometrical interpretation

How to make sense of the effects just described? Perceptual filters can be interpreted to reflect specific characteristics of an underlying geometrical framework [44]. More specifically, we can construct a model of the human observer in which external stimuli map to different locations within a landscape (**Figure 3D**), and the observer acts as an agent that travels from those locations to specific landmarks of particular relevance to the task at hand. For example, the agent may have labeled a specific location as representing the bright bar to-be-detected (“target” landmark, green point in **Figure 3D**), and another location as representing the absence of said bar, i.e. the blank monitor (“blank” landmark, open circles in **Figure 3D**). When a stimulus is presented, the agent positions itself at the location corresponding to the stimulus (black point in **Figure 3D**), travels to the target landmark (green point), and records the traveled distance. The agent then repeats this measurement when traveling from the stimulus location to the blank landmark. Based on these two measurements, the agent makes a determination as to whether the stimulus is best classified as a target or as a blank, depending on its relative vicinity to one or the other. Within this framework, the second-order descriptor reflects the curvature of the landscape in a very specific sense via the notion of manifold [44].

If we accept the above conceptualization, we can readily account for the effects of spatial attention by positing that this factor determines the extent to which the agent is able to navigate the landscape efficiently: when the agent pays attention, it is able to follow the most direct path to the landscape (red path in **Figure 3D**); when the agent does not pay attention, its trajectory is erratic (black path) and it is not able to track the most direct path effectively. The degree to which the agent is able to keep on course depends on how much attention it pays to the landscape. The shape of the landscape is controlled by stimulus contrast: when contrast is low, the landscape is very hilly (higher curvature, black surface in **Figure 3D**); when contrast is high, the landscape becomes flatter (lower curvature, blue surface). An explicit computational implementation of this framework produces descriptors that resemble those measured from humans (compare **Figure 3E–H** with **Figure 1L–O**).

#### From data to geometry

In **Figure 3**, we construct a geometrical framework that translates onto measurable descriptors that are well aligned with their empirical counterparts. This exercise does not come with any strict constraints on the specifics of the chosen geometry: we arbitrarily construct it so that it maps to veridical-looking data descriptors. Can we proceed in the opposite direction, i.e. derive geometry directly from data? In general, it is not possible to achieve this goal because the transition from geometry to data is not invertible [44]: different geometries may map to equivalent data descriptors. Nonetheless, we can approximate this goal by adopting some reasonable assumptions (see Methods). **Figure 4** plots the geometrical reconstructions that result from this data-driven approach, separately for different contrast levels (columns) and attentional states (rows).

Visual inspection of these surfaces suggests that they vary substantially with contrast (compare for example **Figure 4A** with **Figure 4B**, or **Figure 4E** with **Figure 4F**), but little with attention (compare **Figure 4A–C** with **Figure 4E–G**). This observation is confirmed by the dependence of curvature on these factors (**Figure 4D**): curvature is high at low contrast (black distributions are shifted to the right) and low at higher contrasts (purple/blue distributions are shifted to the left), with little dependence on attention (top versus bottom histograms). These results are consistent with the simulated geometrical framework, in which contrast (but not attention) controls the shape of the perceptual surface (transition between black and blue surfaces in **Figure 3D**).

## DISCUSSION

Contrast perception and spatial attention arguably represent the two most fundamental phenomena in vision science. The paramount role of contrast perception in visual processing can be easily gauged via the self-evident consideration that, without contrast, there can be no image, and without image, there can be no vision. No model of visual processing can be taken seriously unless it provides, at the very least, a veridical account of contrast perception. With regard to attention, and more specifically spatial attention, the pervasiveness of this phenomenon (it has been observed in all creatures with an articulated visual system, from fly [57] to man) has led some authors to propose that vision operates in fundamentally different ways within and outside the focus of attention [7], and that attention is intimately connected with visual awareness [9].

Notwithstanding their central role in visual processing, we still lack a comprehensive account of contrast perception and spatial attention that coherently integrates them into a unified framework: the two phenomena are often studied in isolation and/or using different tools, rather than within a common experimental framework. This has led to diverse (sometimes conflicting) accounts [7], some of which appear consistent with the notion that attention is equivalent to contrast enhancement [62, 47], others less obviously accommodated by this interpretation [18, 67]. To make progress in dissecting the different roles played by these phenomena, it is critical that they are assessed and compared using equivalent metrics within the same experimental protocol.

We have achieved the above goal by resorting to rich descriptors that do not depend on contrast for their definition, but rather allow for this parameter to be manipulated in concomitance with (and orthogonally to) attention. We also selected attentional and contrast manipulations that produce nearly identical effects on coarse metrics (sensitivity and internal noise) typically measured by psychophysical studies (**Figure 2A**). This is important, because attention is fundamentally different from contrast in operational terms: attentional deployment can be *prompted* by specific design choices, however its engagement is intrinsic to the observer. For example, observers may have chosen to ignore the distinction between precue and postcue, opting to treat these two configurations as equivalent for the purpose of performing the task. The only robust indicator that this was not the case is the associated change in sensitivity (**Figure 2A,G**).

### Shallow (low-order) versus deep (high-order) inspection of data structure

At the level of inspection afforded by zeroth-order metrics (**Figure 2A,G**), there is no difference between attentional deployment and contrast enhancement. This is not surprising in light of existing evidence [7]. At the first-order level (**Figure 2B,H**), again we find no qualitative difference between the two phenomena: both produce an increase in the amplitude of the first-order filter, consistent with prior literature from both psychophysical [4, 48, 14, 56] and electrophysiological [31] measurements. Based on this characterization up to first-order, we would conclude that paying attention to a visual stimulus is perceptually equivalent, at least coarsely, to turning up its contrast [62, 7].

Our characterization has gone further, extending to second-order descriptors (**Figure 2C,I**). At this level of inspection, the two phenomena produce qualitatively divergent results. We emphasize that this is an experimental fact, not a statement deriving from indirect interpretation of the data via specific theoretical constructs. We do propose that the empirical effects be interpreted within the context of a specific geometrical framework (**Figure 3**), but this interpretation is not necessary to reach the conclusion that, purely on the basis of experimental evidence (**Figure 1M,O, Figure 2E–F,I,J**), attentional deployment and contrast perception are qualitatively different, despite sharing some phenomenological and psychophysical characteristics (as also confirmed by our zeroth-order/first-order measurements). In this sense, our primary conclusions are based on empirical evidence, not on theory/modeling.

### Limitations of generalizability

The tools employed for this study impose technical requirements that limit their applicability to various perceptual contexts of interest. An important limitation pertains to the necessity of applying external noise to the signal-to-be-detected, because reverse correlation critically depends on experimenter-controlled input variability [1, 36]. This methodology also depends on threshold regime for observer performance, so stimulus SNR must be within a suitable range that does not saturate observer accuracy [34]. As a consequence of these technical requirements, our results cannot be readily extrapolated to easily discriminable patterns, such as those often used in visual illusions.

A related limitation constrained the contrast range explored by our measurements. Any meaningful comparison between contrast enhancement and attentional deployment critically relies on these two manipulations producing nearly identical modulations of sensitivity: had we not achieved this goal, any differences at the level of the perceptual filters may have been attributed to imbalanced impact of the applied manipulations. Extensive piloting went into parameterizing our stimuli so that the associated sensitivity changes would be comparable, which explains the excellent match obtained experimentally (solid dots in **Figure 2A**, solid histograms in **Figure 2G**). At the same time, this requirement coerced experimental resolution into the low contrast range (most change in sensitivity occurs between contrasts of 1% and 2%, which are the two levels under comparison in **Figure 2A**). We do not know whether/how our findings may extend to higher contrast levels. Based on existing psychophysical evidence, it is conceivable that they may be absent [11] or substantially different [69] for contrasts above 30%–40%, prompting caution in relating our findings to the contrast dependence of attentional gain in single neurons [53, 65].

### The nature and role of internal noise

It is well established that intrinsic variability of behavioral and neuronal processes is modulated by attentional deployment [27, 10, 32, 28]. In our computational account, we place great emphasis on the intrinsic variability associated with how effectively agents can track shortest distances (geodesics) on the perceptual surface, which we term “geodesic noise.” The effect of attention is ascribed entirely to this factor, while the effect of contrast is ascribed entirely to geometrical reshaping (**Figure 3D**). When these two factors map to empirical descriptors, however, their effects are not separated in straightforward fashion. For example, our measurements of internal noise from the double-pass methodology return larger values at lower contrast levels (blue open symbols in **Figure 2A** fall below unity line), and this effect is captured by our geometrical model (log-ratio between high and low contrasts for internal noise returns a median value of -0.37 across simulations, with lower/upper quartiles of -0.44/-0.29): how can that be, given that contrast in our model only changes surface geometry, not geodesic noise?

This apparently puzzling result is a direct consequence of the specific nature of the source of geodesic noise we implemented in our framework: its intensity scales with the mean of the response it is added to (see Methods), as customarily observed in neurons and observers [12, 15, 68]. This noise type is naturally suggested by our notion of an agent measuring distances on a perceptual landscape: we imagine that this phenomenon is akin to estimating distances in the real world, which follows Weber’s law [13] and thus reflects the noise characteristic just described. Furthermore, it coarsely captures error accumulation in mainstream algorithms for geodesic path exploration [22, 50]. When contrast reduction increases surface curvature, distances on the curved surface are typically stretched to larger values (compare black versus blue paths in **Figure 3D**); for a fixed Fano factor (no change in *relative* intensity) of geodesic noise, this will nevertheless lead to greater internal noise in *absolute* terms.

In other words (rephrasing the above in more intuitive terms), we attribute two different origins to the increase in internal noise associated with poor attention on the one hand [27] (red open symbols in **Figure 2A**), and to low contrast on the other hand [42] (blue open symbols): in the case of attention, it results from a genuine modulation in the amount of noisiness experienced by the agent when exploring the perceptual surface; in the case of contrast, the agent is not impacted in its ability to explore, however increased curvature of the surface means that it must typically travel longer distances, which causes it to accumulate more error over the final estimate of the traveled distance [13]. In this sense, changes in the geometry of the perceptual surface can masquerade as changes in internal noise at the level of experimental descriptors such as those measured here [44] (which exhaust, and extend beyond, all existing psychophysical characterizations of relevant phenomena).

### Geometry versus circuitry

Our model is purely geometrical, however we and others have developed circuit-based accounts of related phenomena. For example, our image-computable model of contrast perception [42] may be adapted to incorporate a role for attention by re-parameterizing specific components, however we were not able to explain all features of our empirical measurements starting from this type of architecture. Similarly, image-computable versions of influential computational models [20, 27] may capture at least some aspects of our results, however our implementation of these models for the task examined here, at least in their standard parameterization, produced results that are inconsistent with our measurements (see Methods). It may be possible to adapt/extend such circuit models to explain the effects we observe, however our own attempts indicate that this would require the addition of numerous hand-engineered solutions. In contrast, our geometrical framework offers a succinct and graspable account of our findings that, starting from a simple premise, effortlessly captures an outsized amount of experimental detail. For example, our model naturally captures both the absence of second-order amplitude change with contrast (**Figure 3H**) and the presence of internal noise reduction with this factor (see preceding discussion); to account for this non-trivial result, circuit models would require extensive ad-hoc tweaking of their parameterization. Furthermore, our model effortlessly reproduces seemingly puzzling features of the data, such as the lack of second-order amplitude modulation with a four-fold contrast enhancement between 1% and 4% (main panel in **Figure 1O**), and yet the appearance of reduced modulation following an additional two-fold enhancement to 8% (inset to **Figure 1O**), as simulated in **Figure 3H** via a simple incremental reduction of surface curvature.

The more general issue that arises from the above considerations, and around which there is active debate in the computational community [24], is whether one should favor accounts based on geometry, or those based on circuitry. On the one hand, geometrical accounts are likely to capture more effectively the representational structure of relevant phenomena, because they ignore mechanistic details in favor of statistical regularities that may better reflect the underlying cognitive architecture [49]. On the other hand, the level of structural detail carried by circuit-based accounts supports more direct interfacing with the underlying neural substrate [24], for example with relation to how specific tissue manipulations may impact the operations of the system. In this study, we measure behavioral descriptors. From the vantage point of behavior as a self-contained natural phenomenon, circuit models do not necessarily bring obvious advantages, while geometrical models provide useful insights of a representational nature that is relevant to behavior itself [49, 46].

Notwithstanding the relative disconnect between geometrical accounts and neural hardware, the structure of our model does speak to the distinction between brain and cognition, at least insofar as this distinction is sometimes deemed useful in the neuroscience community for explanatory purposes [54]. We hypothesize that surface geometry reflects the neural representation of incoming sensory information as instantiated by brain activity [24]; this geometry is shaped by the sensory input (e.g. its contrast). We further hypothesize that internally-driven cognitive processes, such as evaluating which behavioral output should be associated with the current sensory input, reflect operations that are carried out on the surface, such as charting and measuring features of the geometrical landscape. Being internally controlled, these processes are under attentional supervision. This state of affairs may be summarized by stating that sensory inputs attribute shape *to* the geometry, while cognitive processes carry operations *on* the geometry.

At present, it is not possible to assess the applicability of the hypothetical scheme proposed above. However, geometrical techniques are gaining popularity in the analysis of neural population activity [60, 63, 8, 49], potentially supporting characterizations that dovetail the behavioral framework developed here. In the future, we may have access to concomitant neural and behavioral measurements that are sufficiently rich to enable geometrical reconstructions such as those in **Figure 4**. Whether this account will prove useful to our more general understanding of attentional deployment and contrast perception, and potentially other related phenomena, remains to be shown by future studies.

## ACKNOWLEDGMENTS

This study was supported by IIT (grant IVXX000701), the Agence nationale de la recherche (grants ANR-19-CE28-0010-01, ANR-10-LABX-0087, ANR-10-IDEX-0001-02, ANR-22-CE93-0013), and CNRS.

