## Supplementary Information for "Perceptual manifolds capture distinct mechanisms for attentional deployment and contrast enhancement"


**Author name**: Peter Neri
**Author affiliation**:
Italian Institute of Technology, Genoa (Italy)
Laboratoire des Systèmes Perceptifs, Ecole Normale Supérieure, Paris (France)


### Contents



| | | |
|---|---|---|
| **1** | **Exogenous attention** | **2** |
| 1.1 | Stimulus design | 2 |
| 1.2 | Attentional manipulation | 2 |
| 1.3 | Minimization of residual inter-patch/intra-patch uncertainty | 3 |
| 1.3.1 | Inter-patch uncertainty | 3 |
| 1.3.2 | Intra-patch uncertainty | 3 |
| 1.4 | Data mass and data selection | 3 |
| 1.5 | Metric analysis | 3 |
| **2** | **Endogenous attention** | **5** |
| 2.1 | Protocol description | 5 |
| 2.1.1 | Direction-directed attention | 5 |
| 2.1.2 | Color-directed attention | 5 |
| 2.1.3 | Orientation-directed protocol | 5 |
| 2.2 | Attentional manipulation | 5 |
| 2.3 | Data mass and data selection | 7 |
| 2.4 | Feature-based attention boosts filter amplitude | 7 |
| **3** | **Spatial (intra-patch) uncertainty** | **8** |
| 3.1 | Stimulus/task design | 8 |
| 3.2 | Data mass/selection | 8 |
| 3.3 | Spatial certainty differs from attentional deployment | 8 |
| 3.4 | Spatial certainty differs from contrast enhancement | 9 |
| **4** | **Eye movements** | **10** |
| 4.1 | Modifications to the original protocol | 10 |
| 4.2 | Impact (or lack thereof) of fixation compliance | 11 |
| 4.3 | Additional elements arguing against a relevant role for eye movements | 11 |
| **5** | **Applicability (or lack thereof) of canonical models** | **12** |
| 5.1 | Analytical results/considerations (for SNR=0) | 12 |
| 5.1.1 | LN model predicts featureless second-order PFs | 12 |
| 5.1.2 | Energy model predicts featureless first-order PFs | 12 |
| 5.1.3 | PTM predicts negative diagonals for second-order PFs | 12 |
| 5.1.4 | Modified PTM predicts featureless first-order PFs | 15 |
| 5.1.5 | Gain control predicts featureless second-order PFs | 16 |
| 5.2 | Computer simulations | 18 |
| 5.2.1 | Linear/quadratic transducers (LN/energy) | 18 |
| 5.2.2 | PTM and divisive normalization | 18 |
| 5.2.3 | Second-order PFs for arbitrary PTM parameterizations | 19 |
| 5.2.3.1 | Noise-only input stimuli (SNR=0) | 19 |
| 5.2.3.2 | Inclusion of target signal (SNR>0) | 20 |
| 5.2.3.3 | Incompatibility with human PFs | 20 |

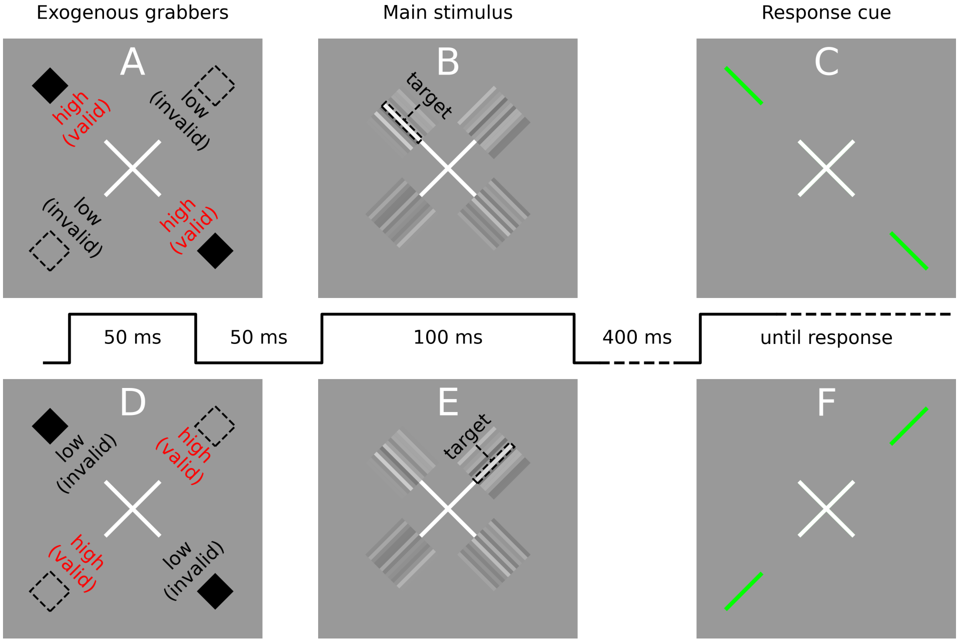


**Figure S1: Structure/timeline of exogenous protocol.** Four-patch stimulus (**B**,**E**) and postcue (here renamed “response cue,” **C**,**F**) are identical to those adopted for main protocol (**Figure 1E–H**). The response cue remains on screen until observers respond. The main stimulus is preceded by exogenous grabbers (**A**,**D**) consisting of two black squares that can appear in one of two configurations: top-left/bottom-right (solid squares in **A**); top-right/bottom-left (indicated by dashed squares in **A**). On high-attention (valid) trials, the locations occupied by the exogenous grabbers match those occupied by response-cue elements; on low-attention (invalid) trials, they do not match.

### 1 Exogenous attention

To isolate the contribution of exogenous attention, we designed a protocol variant that specifically engages this type of attentional deployment (**Figure S1**). This variant is modeled after the valid/invalid Posner cueing paradigm [1,2], transposed from yes-no to 2-alternative-forced-choice (2AFC). We obtained results nearly identical to those observed for the main protocol (top-right insets to **Figure 1L–M**; **Figure S2**).

#### 1.1 Stimulus design

Both precue and postcue were presented on every trial, but the precue was modified to be uninformative throughout, while the postcue remained informative as in the main protocol. To avoid confusion and as a direct reflection of their functional role [2,3], we adopt the term “exogenous grabbers” for the precue, and “response cue” for the postcue. The exogenous grabbers lasted 50 ms and consisted of two rotated (45 degrees) black squares (1-deg×1-deg, see **Figure S1A**,**D**) in place of the two segments adopted for precue elements in the main protocol (green elements in **Figure 1E–H**), centered at the locations previously occupied by the segments. The ISI between exogenous grabbers and stimulus array was reduced to 50 ms. The response cue (**Figure S1C**,**F**) was identical to the postcue in the original protocol (**Figure 1B**), except it appeared 400 ms after stimulus offset and remained on screen until participants pressed the response button. Observers were instructed to select relevant patches exclusively on the basis of the response cue (as in the original protocol for postcue trials), while ignoring the uninformative exogenous grabbers.

#### 1.2 Attentional manipulation

On every trial, one of two configurations was presented. In the “high” attention configuration, equivalent to the “valid” configuration in Posner cueing [1,2], the locations occupied by the uninformative exogenous grabbers matched those occupied by the informative response-cue elements: the two black squares appeared at the positions indicated by the solid black squares in **Figure S1A**, and the response-cue elements consisted of the two green segments in **Figure S1C**; alternatively (randomly selected on every trial), the two black squares appeared at the positions indicated by the dashed square outlines in **Figure S1D**, and the response-cue elements consisted of the two green segments in **Figure S1F**. In the “low” attention configuration, equivalent to the “invalid” configuration in Posner cueing [1,2], the locations of the exogenous grabbers did not match the locations of the response-cue elements: the two black squares appeared at the positions indicated by the dashed square outlines in **Figure S1A**, while the response-cue elements consisted of the two green segments in **Figure S1C**; alternatively, the two black squares appeared at the positions indicated by the solid black squares in **Figure S1D**, while the response-cue elements consisted of the two green segments in **Figure S1F**.

#### 1.3 Minimization of residual inter-patch/intra-patch uncertainty

##### 1.3.1 Inter-patch uncertainty

Because exogenous grabbers provide no information about the potential locations occupied by the upcoming target bar, they do not produce any manipulation of uncertainty about which patch-pair will be relevant for performing the task: on all trials, at the time when the stimulus is presented (**Figure S1B**,**E**), observers have no information about whether the target may be in the top-left/bottom-right patches (as in **Figure S1B**) or in the top-right/bottom-left patches (as in **Figure S1E**). This information only becomes available upon appearance of the response cue (**Figure S1C**,**F**). Therefore, the high/low comparison afforded by the attentional manipulation (Section 1.2) does not involve any concomitant manipulation of inter-patch uncertainty, where the term “inter-patch” refers to uncertainty about which patch-pair is relevant.

##### 1.3.2 Intra-patch uncertainty

We consider an additional potential source of spatial uncertainty, namely uncertainty about the position occupied by the target bar within each patch. Throughout this study, the target bar could only appear at the center of a given patch; the four positions potentially occupied by the target bar were explicitly signposted to observers by the central fixation cross in the shape of an $\times$ (see white element in **Figure S1A**). This cross remained on the screen at all times. The four positions potentially occupied by the target bar were directly aligned with the arms of the cross, and immediately adjacent to them, as demonstrated in **Figure 1E** and **Figure S1B**,**E**. Effectively, the target bar represented a continuation (albeit of different color/contrast) of the fixation arm pointing towards the patch that contained the target. This design was adopted to provide observers with explicit, unambiguous information about where they may expect the target bar to appear at any time (whether on precue/postcue trials in the main protocol, or high/low valid/invalid trials in the exogenous protocol). To ensure that observers understood this configuration, they practiced the task in the absence of noise for high-contrast target bars; under those conditions, it was immediately apparent that the target bar extended from the fixation cross, and they were verbally informed of this stimulus characteristic.

For parafoveal stimuli like those used in this study (centered at 3-deg eccentricity, see **Figure 1E–H**), spatial resolution is around 1–2 arcmin [4]. The width of each bar element was approximately 18 arcmin (13 bars spanned 2.4 deg, see **Figure 1E–H**), i.e. nearly one order of magnitude larger than the acuity limit. Therefore, acuity limitations played no role in our experiments; we attribute the influence of bars surrounding the target position to factors such as flanker facilitation/inhibition [5], crowding [6], or other related phenomena. For lack of a better term, we refer to this collective phenomenon with the term “intra-patch” uncertainty, to draw a sharp distinction with respect to inter-patch uncertainty (discussed in Section 1.3.1 above).

The exogenous grabbers were specifically designed to minimize their potential impact on intra-patch uncertainty: they were square in shape, ensuring that they would provide no useful information about the width of the target bar or its exact position; they did not abut stimulus patches (there was a gap of 0.6 degrees between exogenous grabber and patch), making it unlikely that they would provide any useful alignment information in addition to the more reliable information already provided by the fixation cross. Although improbable, we nevertheless entertain the possibility that some residual intra-patch uncertainty may have been impacted by the exogenous grabbers, and we address this issue further in Section 3.

#### 1.4 Data mass and data selection

We collected 32600 trials from five of the ten observers who participated in the original protocol. Because the modified protocol only involves the equivalent of postcue trials (see above), we measured a higher rate of invalid responses (26%). When plotting perceptual filters (PFs) from this modified protocol in the insets to **Figure 1L**,**M**, we wished to maximize the limited data mass acquired for this experiment while at the same time retaining comparability with the PFs plotted for the original protocol (main panels in **Figure 1L**,**M**). We therefore retained all trials across all SNR levels. To make the resulting PFs comparable with those plotted for SNR=0 from the original protocol, the insets to **Figure 1L**,**M** show PFs computed only from target-absent noise fields.

#### 1.5 Metric analysis

The relatively limited size of the dataset collected for the exogenous experiments precludes extensive statistical assessment of the kind afforded by the main dataset (**Figure 2D–J**). In particular, it is difficult to reliably estimate PFs from individual observers, which makes metric analysis highly vulnerable to measurement noise. Notwithstanding

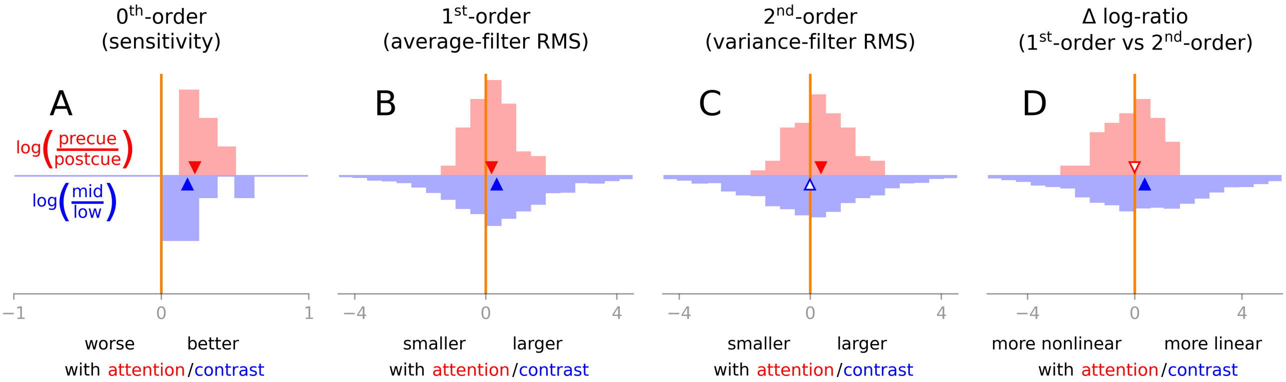


**Figure S2: metric analysis applied to the exogenous dataset parallels results obtained from main dataset.** Plotted to the conventions adopted in **Figure 2G–J**, except solid/open triangles indicate statistically significant/non-significant shifts at a highly permissive (uncorrected for multiple comparisons) p value of $<0.05$. More specifically, we obtained p values of $0.031/0.046/<0.005/0.34$ (sensitivity/first-order RMS/second-order RMS/$\Delta$log-ratio) for attentional deployment, and $<0.01/<10^{-40}/0.27/<10^{-20}$ for contrast enhancement. Internal noise is not plotted in **A** because we did not collect double-pass data for the exogenous protocol.

these difficulties, it is noteworthy that the results obtained from said analysis applied to the exogenous dataset are in excellent agreement with those returned by the main dataset (compare **Figure S2A–D** with **Figure 2G–J**). More specifically, attentional deployment produces statistically significant (filled triangles) positive shifts of all log-ratio metrics (sensitivity, first-order RMS, second-order RMS in **Figure S2A–C**) except for the $\Delta$log-ratio metric, which is centered on zero (red open triangle in **D**). Contrast enhancement does not result in amplitude increase of second-order PFs (blue open triangle in **C**), therefore producing a measurably positive $\Delta$log-ratio shift (blue solid triangle in **D**).

The distributions in **Figure S2**, particularly those for contrast (blue), are spread across a broad range of values with extended tails, no doubt as a consequence of the large measurement noise associated with metric estimates from this dataset (to maximize the number of data points per distribution, we aggregated estimates for separate contrast/SNR levels in the attentional comparison, and for separate cue/SNR levels in the contrast comparison). For this reason, the metric analysis presented here should not be evaluated in isolation, but rather as corroborative to the analysis presented in **Figure 2G–J** for the main dataset: despite the limitations associated with the smaller size of the exogenous dataset, its consistency with the main dataset is highly suggestive of common underlying mechanisms.

### 2 Endogenous attention

To isolate the contribution of endogenous attention, we re-analyzed a previously published dataset involving three manipulations of endogenous feature-based attention [8]: direction-directed, color-directed, and orientation-directed manipulations (we provide a minimal description of the three protocols associated with these manipulations in Section 2.1 below; readers are referred to the original publication [8] for further details). Feature-based attention (FBA) is arguably more suited to the isolation of endogenous attention than spatially-directed attention, because there is evidence that FBA may not involve exogenous attention [10], eliminating (or at least minimizing) any potential contribution from the latter form of attention. The results of this re-analysis indicate that endogenous FBA produces effects akin to those observed for exogenous attention (red elements in **Figure S3I–K**), however they also expose additional phenomena that may not operate under exogenous conditions (see **Figure S3C**, red elements in **Figure S3L**, and Section 2.4).

#### 2.1 Protocol description

##### 2.1.1 Direction-directed attention

In the direction-directed protocol, observers saw four random-dot-kinematograms restricted to four circular patches arranged around fixation (**Figure S3A**). Each patch contained a fixed percentage of signal dots moving in the same “signal” direction, with the remaining dots moving in random directions. The four different patches were randomly assigned one of four different signal directions out of upward, downward, leftward, and rightward (low-opacity red arrows in **Figure S3A**). On each trial, observers were endogenously cued to one of those four motion directions (in the example of **Figure S3A** the cued direction is rightward, as indicated by the high-opacity red arrow centered on fixation), and were asked to indicate which of the four patches contained the cued signal direction (in the example of **Figure S3A** the correct answer is bottom left).

##### 2.1.2 Color-directed attention

In the color-directed protocol, observers saw one large circular patch centered on fixation. This patch contained four groups of dots (equally numerous) defined by four different colors: black, white, green, and red. Each group contained a mixture of signal and noise dots as in the direction-based protocol (see above), and the four different colors were randomly assigned one of four different signal directions out of upward, downward, leftward, and rightward. On each trial, observers were endogenously cued to one of the four colors, and were asked to indicate which signal direction was carried by the cued color group. Notice that, in the direction-directed protocol, endogenous attention was directed to the feature that was manipulated by the noisy perturbation and for which sensory tuning was measured in the form of PFs, i.e. motion direction. In the color-directed protocol, attention is directed to a visual feature (color) that is *orthogonal* to the feature that was manipulated by the noisy perturbation (motion direction; see also [11]).

##### 2.1.3 Orientation-directed protocol

The orientation-directed protocol was conceptually identical to the direction-directed protocol, except the stimulus consisted of oriented (static) segments (half bright, half dark). Each of four patches contained a fixed percentage of signal segments that were all oriented in the same “signal” orientation, while the remaining segments were randomly oriented. The four different patches were randomly assigned one of four different signal orientations out of vertical, horizontal, bottom-left-to-top-right diagonal, and top-left-to-bottom-right diagonal. On each trial, observers were endogenously cued to one of those four orientations and were asked to indicate which of the four patches contained the cued signal orientation.

#### 2.2 Attentional manipulation

For each protocol, the stimulus was preceded and followed by precue and postcue elements. In the “high” attention configuration, the precue was informative (i.e. it provided unambiguous information about the cued direction/color/orientation) and the postcue was uninformative; in the “low” attention configuration, the precue was uninformative and the postcue was informative.

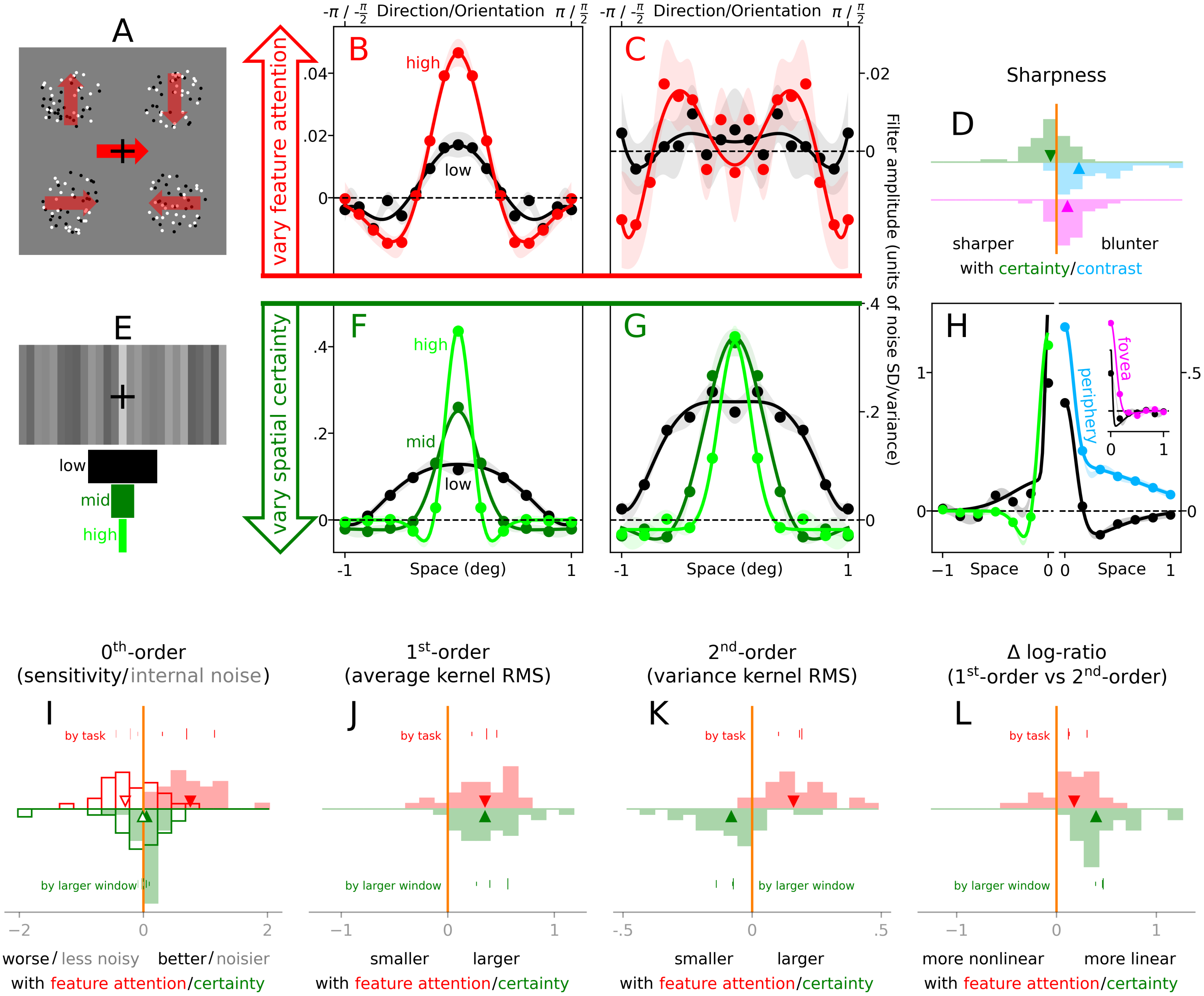



**Figure S3: Impact of feature-based attention (FBA) and spatial (intra-patch) uncertainty.** First-order/second-order perceptual filters (PFs) in **B**/**C** show impact of FBA on direction/orientation tuning across three experimental protocols (**A** illustrates direction-directed protocol; see Section 2.1 for further details). Target-absent PFs in **F**/**G** show impact of spatial certainty: high when target appearance is restricted to small region (green rectangle in **E**), low when restricted to wider region (black rectangle in **E**). **H** shows full (computed from both target-absent and target-present noise fields) first-order PFs for spatial uncertainty (left) and for contrast enhancement (right) in both periphery (cyan) and fovea (magenta). **D** plots log-ratio between high/low certainty (green) and high/low contrast (cyan/magenta) for PF sharpness [7] (spectral centroid). **B**, **C**, **F–H** are plotted to the conventions of **Figure 1L–M**; **D**, **I–L** are plotted to the conventions of **Figure 2G–J**. Size of green segments in **I–L** scales with larger uncertainty window (one of three extents) being compared against smallest window (green element in **E**). Size of red segments in **I–L** refers to different tasks/protocols: direction-directed for small, color-directed for medium, orientation-directed for large. PFs in **B–C** and red elements in **I–L** are computed from dataset in [8]; PFs in **F–G**, **H** (left) and green elements in **D**, **I–L** are computed from dataset in [9]; PFs in **H** (right) and cyan/magenta elements in **D** are computed from dataset in [7].

#### 2.3 Data mass and data selection

We extracted a total of 291644 trials from ten observers that participated in the original study [8]. For these 4AFC protocols, PF computation is complicated by the fact that, on correct trials, the correct rejection class is not unambiguously defined: on every correct trial, there are three noise fields that can be classified as correct rejections, corresponding to the three patches that were correctly rejected by the observer. To maximize data mass, we retained all three noise fields for our analysis. A further complication derives from the fact that all noise fields were associated with a signal component: there were no target-absent noise fields. Furthermore, the configuration SNR=0 was never adopted in these experiments. To retain comparability with the PF analysis in **Figure 1L–O**, **Figure S3B–C** plot PFs computed only from noise fields associated with false alarms and correct rejections, i.e. those most closely resembling target-absent noise fields from the present study.

#### 2.4 Feature-based attention boosts filter amplitude

Both first-order (**Figure S3B**) and second-order (**Figure S3C**) PFs undergo approximate multiplicative scaling under FBA deployment (compare red with black traces), resembling the effect observed for the main protocol (**Figure 1L–M**). We note some differences, however: second-order PFs from FBA experiments present a different structure from first-order PFs (compare traces in **Figure S3C** with those in **Figure S3B**), whereas second-order PFs from the present study appear overall similar to first-order PFs (compare traces in **Figure 1M** with those in **Figure 1L**). These dissimilarities are not surprising given the many procedural differences between the two sets of experiments, in particular the adoption of multiple always-present signals in the previous study (as opposed to one fully specified target that could either be present or absent in the present study), and the application of noisy perturbations along a feature dimension (direction/orientation) in the previous study (as opposed to the spatial dimension in the present study).

Notwithstanding the above-noted differences, metric analysis of individual-observer data across all orders of characterization uncovers similar structures between spatial attention as measured in the present study (**Figure 2G–I**) and feature-based attention as assessed from data collected in the previous study [8] (**Figure S3I–K**). More specifically, sensitivity is increased by FBA (log-ratio values are greater than 0 at $p<10^{-5}$, solid red histogram in **Figure S3I** is shifted to the right of orange vertical line), internal noise is decreased (log-ratio values are smaller than 0 at $p<10^{-4}$, open red histogram in **Figure S3I** is shifted to the left of orange vertical line), first-order amplitude is increased (log-ratio values are greater than 0 at $p<10^{-5}$, red histogram in **Figure S3J** is shifted to the right of orange vertical line), and second-order amplitude is increased (log-ratio values are greater than 0 at $p<10^{-8}$, red histogram in **Figure S3K** is shifted to the right of orange vertical line). The only measurable difference between the two types of attentional deployment at the level of this metric analysis relates to the difference between first-order and second-order boost, which is overall increased by feature-based attention ($\Delta$log-ratio values are greater than 0 at $p<0.005$, red histogram in **Figure S3L** is shifted to the right of orange vertical line; no such shift is observed in **Figure 2J**). This effect, however, remains smaller than the corresponding effect produced by contrast enhancement (blue histogram in **Figure 2J**).

The above results should not be interpreted to indicate that amplitude rescaling is the *only* effect operating across all forms of attentional deployment, not least because our own findings expose noticeable differences between feature-based and spatial attention (see above), and previous evidence (including from our laboratory [8]) indicates that feature-based attention shapes sensory tuning in a manner that differs from spatial attention [12,13], particularly with relation to contrast dependence [14]. Nonetheless, at least for the wide class of protocols we have considered here, amplitude boosting (which we attribute primarily to internal noise reduction, see open red bars in **Figure 2G** and **Figure S3I**) appears to be a prominent feature of attentional deployment across the board.

### 3 Spatial (intra-patch) uncertainty

We re-analyzed a previously published dataset [9] involving explicit manipulations of intra-patch spatial uncertainty for stimulus configurations comparable with those adopted in the present study (we provide a minimal description of the protocol that was utilized to manipulate uncertainty in Section 3.1; readers are referred to the original publication [9] for further details). In these experiments, it is conceivable that some form of sustained endogenous attention was manipulated in concomitance with spatial uncertainty. However, there was no involvement of exogenous attention, removing any potential contribution from this phenomenon. The results (**Figure S3F**,**G**, green elements in **Figure S3D**,**H–L**) expose experimental signatures that differ from those measured for attentional deployment (Section 3.3) and contrast enhancement (Section 3.4).

#### 3.1 Stimulus/task design

The main stimulus consisted of an array of 27 vertical bars centered at fixation (**Figure S3E**) that lasted 50 ms. Two instances of the stimulus appeared in temporal succession on every trial (separated by 500 ms): a “non-target” stimulus containing only noise, and a “target” stimulus containing noise with an added target bright bar. Observers were asked to select the interval (first or second) that contained the target (two-interval forced choice). The structure of the stimuli was identical to that adopted in the main protocol of the present study, except contrast was substantially higher (noise SD set to 10%), SNR was adjusted individually for different observers within the 1–4.5 range (see y values in Figure 2D of the original publication [9]), and the location of the target bar was restricted to a region around fixation that was differently specified on every block by clearly visible uncertainty markers. The markers consisted of red rectangles placed above and below the stimulus. The horizontal extent of the markers explicitly indicated the spatial extent within which the target bar could appear. We tested four (logarithmically spaced) values of 1, 3, 9, and 27 bars (the first three levels are indicated by green, dark green, and black rectangles in **Figure S3E**, respectively). At the beginning of each block the uncertainty markers informed observers of the specific extrinsic uncertainty window that was randomly selected for that block, and remained the same throughout the block.

#### 3.2 Data mass/selection

We analyzed 100320 trials from 10 observers. To support fair comparison across PFs computed from different uncertainty levels, and to align them with the PFs computed for the present study, we restricted PF computation to trials on which the target bar appeared at the central location. By applying this restriction, we are effectively computing PFs solely from trials on which one stimulus contained noise alone and the other stimulus contained an added bright bar at a fixed position in the center of the array, which is the same setting adopted for the present study. PFs for different uncertainty levels were therefore derived from statistically identical stimulus specifications (except for the SNR difference introduced to equalize performance in the earlier study [9], see above), thus mitigating potential concerns about the role of target positioning in determining filter structure. At the same time, an inevitable consequence of the above restriction is that many trials were excluded from the analysis, and the percentage of excluded trials increased with increasing uncertainty: for the smallest uncertainty window (green rectangle in **Figure S3E**), the target bar was always restricted to the central position, so all trials were retained; for larger uncertainty windows, like the 9-bar configuration (black rectangle in **Figure S3E**), the target bar could appear at the central position with a probability of 1/9, which led to an equivalent (much reduced) retention rate of analyzed trials. To further align PFs with those presented in **Figure 1L–O** (which refer to SNR=0, a configuration that was not investigated in the prior study [9]), we show target-absent PFs in **Figure S3F–G**.

#### 3.3 Spatial certainty differs from attentional deployment

Uncertainty manipulations produce complex effects: first-order PFs become broader with higher uncertainty (an intuitively sensible result), and the amplitude of second-order PFs does not scale with uncertainty in the manner observed for attention (**Figure S3G**). This observation is supported by scalar metric analysis: second-order amplitude decreases with certainty (log-ratio values are smaller than 0 at $p<0.0005$, green histogram in **Figure S3K** is shifted to the left of orange vertical line), producing a pattern that mirrors contrast enhancement (blue/cyan/magenta elements in **Figure 2I**), not spatial attention (red elements in **Figure 2I**). Furthermore, first-order amplitude increases with certainty (log-ratio values are greater than 0 at $p<10^{-8}$, green histogram in **Figure S3J** is shifted to the right of orange vertical line), and so does the difference between first-order and second-order boost ($\Delta$log-ratio values are greater than 0 at $p<10^{-8}$, green histogram in **Figure S3L** is shifted to the right of orange vertical line), which again aligns with the effects we observed for contrast enhancement (blue elements in **Figure 2H**,**J**). We alert readers to the fact that the impact of uncertainty on sensitivity cannot be assessed transparently from the data in the prior study [9], because stimulus SNR was adjusted individually to yield threshold performance ($d' \approx 1$) across uncertainty levels. It is therefore unsurprising that sensitivity remains stable in the face of changing uncertainty (log-ratio values are no different than 0 at $p > 0.05$, solid green histogram in **Figure S3I** is centered near orange vertical line). Perhaps surprisingly, internal noise (which is not expected to depend on SNR [7]) is not affected by uncertainty (log-ratio values are no different than 0 at $p = 0.34$, open green histogram in **Figure S3I** is centered near orange vertical line), as already reported in the original study [9].

#### 3.4 Spatial certainty differs from contrast enhancement

The similarities between the effects associated with spatial uncertainty manipulations (green elements in **Figure S3I–L**) and those produced by contrast enhancement (blue/cyan/magenta elements in **Figure 2G–J**) raise the possibility that the effects reported for contrast in the present study may in fact be attributable to spatial uncertainty. This interpretation can be ruled out based on two empirical observations (see below).

First, the effects reported for contrast enhancement in this study are not only corroborated by the additional results from the earlier study [7] for peripheral targets (cyan elements in **Figure 2G–J**, computed from 137650 trials collected in 8 observers), but also for foveal targets (magenta elements in **Figure 2G–J**, computed from 114353 trials collected in 8 observers). In the foveal experiments, there was effectively zero spatial uncertainty regarding the location of target appearance (it was centered on fixation): if the effects of contrast enhancement reported in this study (and in the earlier study [7] for peripheral targets) were due to potential changes in spatial uncertainty, those effects should be absent in the foveal configuration (contrary to the trends exposed by the magenta elements in **Figure 2G–J**).

The second relevant observation relates to the manner in which the shape of first-order PFs (computed from all noise fields) changes under contrast and uncertainty manipulations. As extensively documented in [7], increasing contrast shifts first-order PFs from bandpass (at low contrast) to lowpass (at high contrast; see **Figure S3H**, right-hand side). Uncertainty produces the opposite result: increasing certainty shifts first-order PFs from lowpass (at low certainty) to bandpass (at high certainty; see **Figure S3H**, left-hand side). These opposite trends are confirmed by scalar metric analysis using a sharpness metric (spectral centroid [7]) designed to capture the extent to which the filter is bandpass as opposed to lowpass (**Figure S3D**).

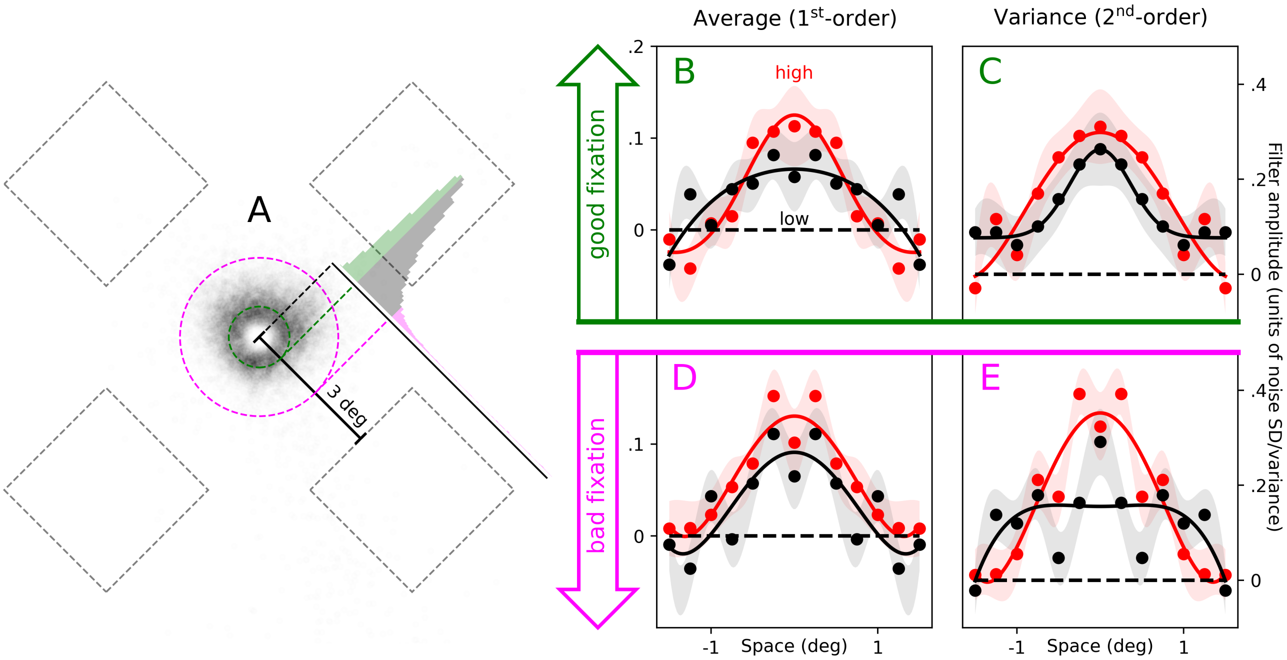



**Figure S4: Fixation compliance does not impact attentional effects.** Each dot in **A** plots the most distant location with respect to the central fixation cross reached by the tracked eye coordinates on a given trial (different dots refer to different trials). The associated histogram shows the distribution of the maximum distance across trials, with lower/upper quartiles indicated by green/magenta coloring (regions marking quartile transitions are shown by green/magenta dashed circles centered on fixation). Dashed squares indicate regions occupied by the four stimulus patches. First-order/second-order PFs computed separately from lower and upper quartiles are shown in **B**/**C** and **D**/**E**, respectively (plotted to the conventions adopted in **Figure 1L–M**).

### 4 Eye movements

The timing/structure of the precue/postcue protocol (**Figure 1A–D**) allows for the possibility that precue-dependent eye movements may be executed during stimulus presentation. To study the potential impact of this factor on the precue/postcue comparison, we collected 21500 trials from three observers while monitoring their eye position via an EyeLink 1000 infrared system (SR Research Ltd. Ontario, Canada). Two of the three observers had already participated in the main experiments; the remaining observer was author PN.

#### 4.1 Modifications to the original protocol

For practical reasons, access to the eye-tracking device was incompatible with concomitant display on the CRT monitor. This limitation made it necessary to switch to an OLED display (ASUS PG27AQDM), which precluded accurate rendering of stimuli at very low contrast (around the 1% level). We therefore collected data only for a fixed contrast level of 2% (background luminance of the gamma-corrected display was 85 $cd/m^2$). The lack of contrast manipulation bears no impact on the significance of these control experiments, because potential concerns about noncompliant fixation only apply to the precue/postcue manipulation, not to the contrast manipulation. To reduce the possibility that noncompliant fixation would land the fovea within one of the four stimulus patches, we increased patch eccentricity so that the inner edge of each patch was 3 degrees (rather than 2 degrees) away from fixation (see **Figure S4A**; we also slightly increased patch size from 2.6 degrees to 3 degrees). Viewing distance was 57 cm.

To monitor stable performance of the eye-tracking device, each 100-trial block was preceded by a brief calibration phase during which observers were asked to maintain their gaze on a black dot that, starting from fixation, moved to the center of each patch in clockwise fashion beginning with the upper-right patch, and finally returned to fixation. Eye coordinates were aligned to the coordinates returned by this calibration phase separately for each block, to avoid potential misalignments associated with changes in participant posture between blocks (e.g. following a brief pause during which they disengaged from the chin rest). Stimulus timing was identical to the timing adopted in the main experiments (cue duration of 100 ms, interval between cue and stimulus of 200 ms, stimulus duration of 100 ms).

#### 4.2 Impact (or lack thereof) of fixation compliance

On each trial, we computed the *maximum* distance of tracked fixations from the fixation cross over the 1-second window during which the stimulus was presented (starting 300 ms before the precue epoch, and ending with the postcue epoch). The measured distribution of maximum distance across trials (dots/histogram in **Figure S4A**) shows overall good fixation compliance. This result is unsurprising, because stimulus/task design attached no incentive to eye movements (relevant patches were always on opposite sides of fixation, so that any eye movements towards a given patch would incur a processing cost for the opposite patch). We binned trials into lower/upper quartiles for maximum distance (green/magenta regions in **Figure S4A**), and computed PFs separately from the two quartiles. PF amplitude increased with attention (precue versus postcue) for both quartiles (**Figure S4B–E**), although results from the upper quartile (poorer fixation) appear noisier than those obtained from the lower quartile (compare **Figure S4D–E** with **Figure S4B–C**).

The relatively limited size of the dataset collected for these control experiments precludes meaningful statistical assessment of the above-detailed effects, and is only meant as corroborative. Please see below for additional arguments against a potential role of fixation compliance.

#### 4.3 Additional elements arguing against a relevant role for eye movements

The persistence of the attentional effect on PF amplitude in the exogenous protocol (Section 1) cannot be attributed to a difference in fixation pattern: at the time when the uninformative attention grabbers are presented (**Figure S1A**,**D**), visual stimulation is indistinguishable between the high-attention and the low-attention conditions: this distinction is only instantiated by the response cue (**Figure S1C**,**F**), which appears 400 ms after the stimulus array has already disappeared. Any intervening eye movements during presentation of the stimulus array would therefore be decoupled from the high-attention/low-attention distinction. If PF amplitude boosting is caused by differential eye movement patterns, we would expect this effect to disappear in the exogenous protocol, contrary to empirical observation (insets to **Figure 1L**,**M**; **Figure S2**).

Additional evidence against the relevance of fixation compliance is provided by the persistence of PF amplitude boosting effected by FBA (**Figure S3B–C**): in the feature-based experiments, endogenous cueing was not spatially directed, but feature directed (to a specific direction/orientation across the entire display). Any pattern of intervening eye movements would be effectively the same between precue and postcue conditions in those experiments. If PF amplitude boosting is caused by differential eye movement patterns, we would expect this effect to disappear in the feature-based experiments, again contrary to empirical observation.

### 5 Applicability (or lack thereof) of canonical models

We consider four canonical operators commonly adopted in computational vision: the linear-nonlinear (LN) model [15], the energy model [16], the perceptual template model (PTM) [17], and divisive gain control [18].

#### 5.1 Analytical results/considerations (for SNR=0)

##### 5.1.1 LN model predicts featureless second-order PFs

The most common modeling tool in computational neuroscience is the linear-nonlinear (LN) model [15, 19, 20]. In vision science, this model is often termed linear amplifier model (LAM) [21], linear observer model [22], or template-matcher [20]. In the context of the geometrical framework adopted in **Figure 3A–D**, this model maps to a flat surface. The empirical measurements in this study are inconsistent with the LN model, which predicts that second-order kernels must be featureless [23, 24]; this prediction runs contrary to the clearly structured modulations empirically observed for human second-order PFs (**Figure 1M**,**O**).

##### 5.1.2 Energy model predicts featureless first-order PFs

The next most common modeling tool in visual neuroscience is the energy model [16]. The empirical measurements in this study are inconsistent with the energy model, which predicts that first-order PFs for SNR=0 must be featureless [24, 25]; this prediction runs contrary to the clearly structured modulations empirically observed for human first-order PFs (**Figure 1L**,**N**).

##### 5.1.3 PTM predicts negative diagonals for second-order PFs

PTM defines template output as proportional to stimulus contrast [17, 26, 27] (whether it is subsequently subjected to exponentiation [26, 27] or not [17]). Like the energy model (Section 5.1.2), this formulation produces featureless first-order PFs for SNR=0 (see Proposition 4), and is therefore incompatible with human data (**Figure 1L**,**N**). To confer some degree of human compatibility to PTM, in this section we define the output as odd-symmetric (see Proposition 1).

When our adaptation of PTM is subjected to reverse-correlation analysis, the resulting second-order PFs present negative modulations along the diagonal region (or no modulation at all). This result is inconsistent with the clearly structured positive modulations empirically observed for humans (**Figure 1M**,**O**). We start by demonstrating this result for the single-pixel case (input stimulus consists of a scalar value) and for multiplicative noise that scales with template output in Proposition 1. We then extend this result to other forms of multiplicative noise and to the inclusion of additive noise in the Corollary section, and to the multivariate case in Proposition 2. We restrict our analytical derivations to SNR=0.

**Proposition 1**: *Let* $X_1, X_2 \overset{i.i.d.}{\sim} \mathcal{N}(0,1)$ *and* $W = Z_1 - Z_2$*, where* $Z_i = X_i^\gamma + Y_i$ *with* $Y_i | X_i = x_i \sim \mathcal{N}(0, g(x_i^\gamma)^2)$ *and* $\gamma \in 2\mathbb{Z}_{(2)}^{+} + 1$. *Assuming* $g : \mathbb{R} \to [0, \infty)$ *is a non-negative, strictly monotonically increasing function, we have:*

$$\text{Var}(X_1 | W < 0) - \text{Var}(X_1 | W > 0) > 0$$

*Contextualization*: We formalize a setting in which every trial involves two input scalar stimuli $x_1, x_2$ drawn from Gaussian noise (both stimuli are noise-only: SNR=0). They are weighted by template $w$ (scalar). Without loss of generality, $w = 1$: the outputs of the template to the two input stimuli remain $x_1, x_2$. These outputs are subjected to an odd static monotonically increasing nonlinearity (via exponentation to a positive rational number with odd numerator and odd denominator $\gamma$), and corrupted by multiplicative Gaussian noise $Y$ with standard deviation $g(x^\gamma)$ (being a standard deviation, $g(.) \geq 0$). The resulting variables $Z_1, Z_2$ represent PTM responses in the absence of additive noise (we incorporate this latter component in the Corollary below). We generate final decision variable $W$ by taking their difference and choosing stimulus $x_1$ ($x_2$) when $W > 0$ ($W < 0$). The single-pixel second-order PF is $\text{Var}(X_1 | W > 0) - \text{Var}(X_1 | W < 0) + \text{Var}(X_2 | W < 0) - \text{Var}(X_2 | W > 0)$ [24]. Symmetry dictates that $\text{Var}(X_1 | W > 0) = \text{Var}(X_2 | W < 0)$ and $\text{Var}(X_1 | W < 0) = \text{Var}(X_2 | W > 0)$, hence the second-order PF is twice $\text{Var}(X_1 | W > 0) - \text{Var}(X_1 | W < 0)$. We wish to demonstrate that this term is negative, which is equivalent to demonstrating the inequality stated in the Proposition.

*Proof.* Using $P(W<0)=P(W>0)=\frac{1}{2}$ ($W$ is symmetric around $0$) and $\mathbb{E}[X_1]=0$, we can write:

$$\mathbb{E}[X_1] = \frac{1}{2}\mathbb{E}[X_1|W<0] + \frac{1}{2}\mathbb{E}[X_1|W>0]$$

$$\mathbb{E}[X_1|W<0] = -\mathbb{E}[X_1|W>0]$$

Therefore, the proposed inequality is equivalent to:

$$\mathbb{E}[X_1^2|W<0] - \mathbb{E}[X_1^2|W>0] > 0$$

Let $u(x_1,x_2)=\dfrac{x_1^\gamma - x_2^\gamma}{\sqrt{g(x_1^\gamma)^2+g(x_2^\gamma)^2}}$. Using $\mathbb{P}(W<0|x_1,x_2)=\Phi(u(x_2,x_1))$ and $\mathbb{P}(W>0|x_1,x_2)=\Phi(u(x_1,x_2))$:

$$\mathbb{E}[X_1^2|W<0] = 2\int_{\mathbb{R}^2} x_1^2\, \Phi(u(x_2,x_1))\phi(x_1)\phi(x_2)\,dx_1\,dx_2$$

$$\mathbb{E}[X_1^2|W>0] = 2\int_{\mathbb{R}^2} x_1^2\, \Phi(u(x_1,x_2))\phi(x_1)\phi(x_2)\,dx_1\,dx_2$$

Taking the difference of these two terms (and using $\Phi(-u)-\Phi(u)=1-2\Phi(u)$) yields:

$$\mathbb{E}[X_1^2|W<0] - \mathbb{E}[X_1^2|W>0] = 2\int_{\mathbb{R}^2} x_1^2\left[1-2\Phi(u(x_1,x_2))\right]\phi(x_1)\phi(x_2)\,dx_1\,dx_2$$

By exploiting the anti-symmetry of $1-2\Phi(\cdot)$ under variable exchange $x_1 \leftrightarrow x_2$, we can rewrite $x_1^2$ as $\frac{1}{2}(x_1^2-x_2^2)$:

$$\text{Var}(X_1|W<0) - \text{Var}(X_1|W>0) = \int_{\mathbb{R}^2} (x_1^2-x_2^2)\left[1-2\Phi(u(x_1,x_2))\right]\phi(x_1)\phi(x_2)\,dx_1\,dx_2$$

Let integrand $I(x_1,x_2) = (x_1^2-x_2^2)\left[1-2\Phi(u(x_1,x_2))\right]\phi(x_1)\phi(x_2)$.

Because $\phi(x_1)\phi(x_2)$ is circularly symmetric around the origin, we partition $\mathbb{R}^2$ into two regions: region A where $x_1^2-x_2^2>0$, and region B where $x_1^2-x_2^2<0$. By swapping dummy variables $x_1 \leftrightarrow x_2$ in region B and using the anti-symmetry of $1-2\Phi(\cdot)$, we see that the integral over region B is identical to that over region A:

$$\int_{\mathbb{R}^2} I(x_1,x_2)\,dx_1dx_2 = 2\iint_{|x_1|>|x_2|} I(x_1,x_2)\,dx_1\,dx_2$$

We therefore only need to analyze region A ($|x_1|>|x_2|$), which naturally splits into two sub-regions: region $A_1$ where $x_1>|x_2|$, and region $A_2$ where $x_1<-|x_2|$. Consider pairing any point $(x_1,x_2)\in A_1$ with its sign-reflected counterpart $(-x_1,-x_2)\in A_2$. Because $\phi(x_1)\phi(x_2)=\phi(-x_1)\phi(-x_2)$:

$$\text{contribution at } (x_1,x_2) = (x_1^2-x_2^2)\left[1-2\Phi(u(x_1,x_2))\right]$$

$$\text{contribution at } (-x_1,-x_2) = (x_1^2-x_2^2)\left[1-2\Phi(u(-x_1,-x_2))\right]$$

Using $1-2\Phi(-d)=2\Phi(d)-1$, the sum of these contributions is:

$$\text{S} = (x_1^2-x_2^2)\left[2\Phi\left(\frac{x_1^\gamma-x_2^\gamma}{\sqrt{g(-x_1^\gamma)^2+g(-x_2^\gamma)^2}}\right) - 2\Phi\left(\frac{x_1^\gamma-x_2^\gamma}{\sqrt{g(x_1^\gamma)^2+g(x_2^\gamma)^2}}\right)\right]$$

We will now demonstrate that S is strictly positive. Recall that $(x_1,x_2)\in A_1$, so $x_1^\gamma-x_2^\gamma>0$ and $x_1^2-x_2^2>0$. Because $\Phi$ is positive monotonic, we are left with demonstrating that:

$$\sqrt{g(-x_1^\gamma)^2+g(-x_2^\gamma)^2} < \sqrt{g(x_1^\gamma)^2+g(x_2^\gamma)^2}$$

or, equivalently, that:

$$h(x_1)-h(-x_1) > h(-x_2)-h(x_2)$$

where $h(x)=g(x^\gamma)^2$ is strictly increasing (because $g(.)\geq 0$ and strictly increasing). For any $x_2$, we can write:

$$h(|x_2|)-h(-|x_2|) \geq h(-x_2)-h(x_2)$$

The left-hand side measures the total change of $h(x)$ over the interval $[-|x_2|,|x_2|]$. Since $x_1>|x_2|\geq 0$, the interval $[-x_1,x_1]$ strictly contains $[-|x_2|,|x_2|]$:

$$[-x_1,x_1] \supset [-|x_2|,|x_2|]$$

Because $h(x)$ strictly increases across the entire real line, its net change across the larger interval $[-x_1,x_1]$ is greater than its net change across the smaller sub-interval $[-|x_2|,|x_2|]$, yielding:

$$h(x_1)-h(-x_1) > h(|x_2|)-h(-|x_2|) \geq h(-x_2)-h(x_2)$$

which completes the proof. $\square$

**Corollary 1:** *Proposition 1 holds when* $Z_i=X_i^\gamma+Y_i+T_i$ *where* $T_i\sim\mathcal{N}(0,k^2)$ *for arbitrary constant* $k$.

*Contextualization*: Incorporates additive noise with standard deviation $k$, as originally formulated in PTM [17].

*Proof.* We have $u(x_1,x_2)=\dfrac{x_1^\gamma-x_2^\gamma}{\sqrt{g(x_1^\gamma)^2+g(x_2^\gamma)^2+k^2}}$, which does not impact any step in the original proof. $\square$

**Corollary 2:** *When* $g$ *is strictly monotonically decreasing, the opposite inequality applies:*

$$\text{Var}(X_1|W<0) - \text{Var}(X_1|W>0) < 0$$

*Contextualization*: This formulation implies that the intensity of multiplicative noise is inversely related to the intensity of filter outputs, for which there is no provision in PTM [17, 21, 28] or any other implementation of this notion in visual neuroscience [29].

*Proof.* The proof remains the same, except the direction of the inequality involving $h$ must be inverted to $h(x_1)-h(-x_1) < h(-x_2)-h(x_2)$. $\square$

**Corollary 3:** *When* $g$ *is an even function, equality applies:*

$$\text{Var}(X_1|W<0) - \text{Var}(X_1|W>0) = 0$$

*Contextualization*: This specification for multiplicative noise reflects standard PTM formulations [17] (e.g. $g(x)=x^2$ or $g(x)=|x|$). The equality above implies that the second-order PF for stimulus SNR=0 is featureless.

*Proof.* $g(x)=g(-x)$ means that $\sqrt{g(-x_1^\gamma)^2+g(-x_2^\gamma)^2}=\sqrt{g(x_1^\gamma)^2+g(x_2^\gamma)^2}$ (recall that $\gamma\in 2\mathbb{Z}_{(2)}^{+}+1$). The corresponding terms cancel out in the expression for S, making it identically 0. $\square$

**Proposition 2**: *Let* $\boldsymbol{S}_1=(S_{1,1},\ldots,S_{1,N})^T\sim\mathcal{N}(\mathbf{0},\mathbf{I}_N)$ *and* $\boldsymbol{S}_2=(S_{2,1},\ldots,S_{2,N})^T\sim\mathcal{N}(\mathbf{0},\mathbf{I}_N)$ *be independent standard normal random vectors. Define* $X_1=\boldsymbol{w}^T\boldsymbol{S}_1$ *and* $X_2=\boldsymbol{w}^T\boldsymbol{S}_2$ *for a fixed, normalized template* $\boldsymbol{w}\in\mathbb{R}^N$ *with* $\|\boldsymbol{w}\|_2=1$. *Define* $W$ *as in Proposition 1. Assuming* $g(x)>0$ *is strictly monotonically increasing, we have:*

$$\sum_{i=1}^{N}\text{Var}(S_{1,i}|W<0) - \sum_{i=1}^{N}\text{Var}(S_{1,i}|W>0) > 0$$

*Contextualization*: Proposition 2 extends Proposition 1 to the multivariate case of an input stimulus specified by vector $\boldsymbol{S}$ in place of the single-pixel stimulus $X$.

*Proof.* Construct an $N\times N$ orthonormal matrix $\mathbf{R}$ with first row $\boldsymbol{w}^T$. Define rotated coordinate vectors:

$$\tilde{\boldsymbol{S}}_1 = \mathbf{R}\boldsymbol{S}_1, \quad \tilde{\boldsymbol{S}}_2 = \mathbf{R}\boldsymbol{S}_2$$

Because orthonormal transformations preserve total variance across components, we can write:

$$\sum_{j=1}^{N}\text{Var}(S_{1,j}|W<0) - \sum_{j=1}^{N}\text{Var}(S_{1,j}|W>0) = \sum_{j=1}^{N}\text{Var}(\tilde{S}_{1,j}|W<0) - \sum_{j=1}^{N}\text{Var}(\tilde{S}_{1,j}|W>0)$$

By construction of matrix $\mathbf{R}$, the first component $\tilde{S}_{1,1}=\boldsymbol{w}^T\boldsymbol{S}_1$ of vector $\tilde{\boldsymbol{S}}_1$ is $X_1$, and its remaining orthogonal components $\{\tilde{S}_{1,2},\ldots,\tilde{S}_{1,N}\}$ are standard normal and independent of $X_1$. Because the output of $g$ depends on the projected signal $X=\boldsymbol{w}^T\boldsymbol{s}$, the decision variable $W$ depends only on $\tilde{S}_{1,1}$ and $\tilde{S}_{2,1}$, and is completely independent of the remaining components. We therefore have:

$$\text{Var}(\tilde{S}_{1,j}|W<0) - \text{Var}(\tilde{S}_{1,j}|W>0) = 0 \quad \text{for all } j \geq 2$$

leaving only the first rotated component $\tilde{S}_{1,1}=X_1$ to contribute to the total variance of $\tilde{\boldsymbol{S}}_1$:

$$\begin{aligned}
\sum_{i=1}^{N} \text{Var}(S_{1,i}|W<0) - \sum_{i=1}^{N} \text{Var}(S_{1,i}|W>0) &= \text{Var}(\tilde{S}_{1,1}|W<0) - \text{Var}(\tilde{S}_{1,1}|W>0) \\
&= \text{Var}(X_1|W<0) - \text{Var}(X_1|W>0)
\end{aligned}$$

The multivariate case therefore reduces to the single-scalar case already analyzed in Proposition 1. □

**Corollary 4:** *Corollaries 1–3 transparently carry over from Proposition 1 to Proposition 2. More specifically: Proposition 2 holds when additive noise source $T$ is incorporated; when $g(x)$ is strictly monotonically decreasing, the opposite inequality applies; when $g(.)$ is an even function, equality applies.*

*Proof.* Self-evident. □

##### 5.1.4 Modified PTM predicts featureless first-order PFs

In its original formulation [17], PTM applied nonlinear exponent $\gamma$ to the output from the template for the purpose of specifying multiplicative noise (see equation 2 and second term of equation 4 in [17]), but the main template drive ($X_i$ in our formulation) remained not exponentiated (see equation 1, first term in equation 4, and numerator of equation 5 in [17]). In Section 5.1.3, this corresponds to $\gamma=1$ (modulo contrast conversion, see above). In subsequent implementations [26,27], $\gamma$-exponentiation was also applied to the main drive (see equation 2 and first term of equation 3 in [26]). Below we consider this PTM variant for SNR=0.

In general, it is not possible to allow for $\gamma \in \mathbb{R}^+$ in the definition of decision variable $Z_i$ within Propositions 1–2 and Corollaries 1–4, because $X_i$ can take negative values (it is only applicable to consider $\gamma \in \mathbb{Z}^+_{(2)}$). However, PTM consistently specifies the output of the front-end template as incorporating the stimulus solely with reference to its contrast $c$ [17,26,27]: because $c$ is strictly positive, if we consider $c^\gamma$ (or $(\beta c)^\gamma$ to account for template gain factor $\beta$, see equation 2 in [26]), then $\gamma \in \mathbb{R}^+$ is admissible ($\gamma \leq 0$ is not applicable, as this would result in negative sensitivity).

To make our analysis as general as possible, we consider both options above: application of $\gamma \in 2\mathbb{Z}^+_{(2)}$ directly to $X_i$ in Proposition 3 (the case $\gamma \in 2\mathbb{Z}^+_{(2)}+1$ has already been considered in Proposition 1), and computation of contrast $c$ from $X_i$ before application of $\gamma \in \mathbb{R}^+$ in Proposition 4. We show that, in both cases, first-order PFs are featureless, contradicting empirical evidence (**Figure 1L**,**N**).

**Proposition 3**: *Specify $\gamma \in 2\mathbb{Z}^+_{(2)}$ in Proposition 1. We have:*

$$\mathbb{E}[X_1|W>0] = \mathbb{E}[X_1|W<0] = 0$$

*Contextualization*: The single-pixel first-order PF is computed as $\mathbb{E}[X_1|W>0]-\mathbb{E}[X_1|W<0]+\mathbb{E}[X_2|W>0]-\mathbb{E}[X_2|W<0]$ [30]. Symmetry dictates that $\mathbb{E}[X_1|W>0]=\mathbb{E}[X_2|W>0]$ and $\mathbb{E}[X_1|W<0]=\mathbb{E}[X_2|W<0]$, so the first-order PF is twice $\mathbb{E}[X_1|W>0] - \mathbb{E}[X_1|W<0]$. For $\gamma \in 2\mathbb{Z}^+_{(2)}$, we wish to demonstrate that this term is 0 (implied by statement in the Proposition), which corresponds to a featureless first-order PF.

*Proof.* When $\gamma \in 2\mathbb{Z}^+_{(2)}$, decision variable $Z_i$ is even-symmetric with respect to $X_i$: $Z_i(X_i)=Z_i(-X_i)$. In turn, this means that $W$ is blind to the sign of $X_i$. As a consequence:

$$\mathbb{E}[X_1|W>0] = \mathbb{E}[-X_1|W>0] = -\mathbb{E}[X_1|W>0]$$

which implies $\mathbb{E}[X_1|W>0]=0$. An equivalent expression applies to $\mathbb{E}[X_1|W<0]$. □

**Proposition 4**: *Replace $X_i^\gamma$ with $c(X_i)^\gamma$ in Proposition 1 where $c(x) \geq 0$ is an even-symmetric function, and admit $\gamma \in \mathbb{R}^+$. We then have:*

$$\mathbb{E}[X_1|W>0] = \mathbb{E}[X_1|W<0] = 0$$

*Contextualization*: In order for the modified PTM formulation to accommodate $\gamma \in \mathbb{R}^+$, we must convert $X_i$ to contrast (as specified by said formulation [26, 27]). The most suitable, and widely accepted, contrast measure for complex (e.g. noisy) stimuli is RMS contrast [31]. Whichever formulation is adopted, contrast is by definition polarity-independent [32] (even function, as defined in the Proposition).

*Proof.* The decision variable $Z_i$ is evidently blind to the sign of $X_i$, and so is $W$. As a consequence, the proof reverts to the proof above for Proposition 3. □

**Corollary 5:** *When the definition of $X_i$ is extended to the multivariate case in the manner of Proposition 2, Proposition 4 still applies:*

$$\mathbb{E}[S_{1,i}|W>0] = \mathbb{E}[S_{1,i}|W<0] = 0 \quad \forall i$$

*Proof.* Whichever definition of contrast is adopted (in this context the most suitable one would be $\|\boldsymbol{S}\|_2$ [31]), $Z_i$ (and therefore $W$) remains blind to sign inversion of stimulus $\boldsymbol{S}$. It follows that

$$\mathbb{E}[S_{1,i}|W>0] = \mathbb{E}[-S_{1,i}|W>0] = -\mathbb{E}[S_{1,i}|W>0] \quad \forall i$$

and equivalently for $\mathbb{E}[S_{1,i}|W<0]$. □

##### 5.1.5 Gain control predicts featureless second-order PFs

We consider implementations of gain control involving divisive normalization [33], a canonical computation in vision science [18]. It is known that, to a coarse degree, this model behaves similarly to PTM with $g(x)=x^2$ [17]. We therefore expect that this model should generate featureless second-order PFs for SNR=0 (see Corollary 3). Below we demonstrate this prediction analytically for a simplified implementation of divisive normalization.

**Proposition 5**: Define $X_1, X_2, W$ as in Proposition 1, and $\epsilon_1, \epsilon_2 \overset{\text{i.i.d.}}{\sim} \mathcal{N}(0, \sigma_\epsilon^2)$ be independent Gaussian random variables. Redefine $Z_1, Z_2$ as $Z_i = \frac{X_i}{k+(X_i+\epsilon_i)^2}$ for $k>0$. Then:

$$\text{Var}(X_1|W>0) - \text{Var}(X_1|W<0) = 0$$

*Contextualization:* We borrow the structure adopted for Proposition 1, except we replace output $Z$ of the operator with a self-normalized variant of output $X$ of the front-end filter. The normalizing term is consistent with standard formulations of divisive normalization [33]: it involves squaring filter output $X$ corrupted by Gaussian noise $\epsilon$, and adding constant $k$. As already elaborated when contextualizing Proposition 1, the equality in Proposition 5 is equivalent to the statement that the diagonal of the second-order PF is featureless.

*Proof.* Because $X_1, X_2, \epsilon_1, \epsilon_2$ are independent zero-mean normal random variables, their joint density function is radially symmetric with respect to joint negation map $(X_1, X_2, \epsilon_1, \epsilon_2) \mapsto (-X_1, -X_2, -\epsilon_1, -\epsilon_2)$, meaning that this map preserves distributional equivalence.

Evaluating $Z_i$ under this map shows that it is an odd function of the joint pair $(X_i, \epsilon_i)$:

$$Z_i(-X_i, -\epsilon_i) = \frac{-X_i}{k + ((-X_i) + (-\epsilon_i))^2} = -\frac{X_i}{k + (X_i + \epsilon_i)^2} = -Z_i(X_i, \epsilon_i)$$

It immediately follows that the same applies to $W = Z_1 - Z_2$:

$$W(-X_1, -X_2, -\epsilon_1, -\epsilon_2) = -Z_1(X_1, \epsilon_1) - (-Z_2(X_2, \epsilon_2)) = -W(X_1, X_2, \epsilon_1, \epsilon_2)$$

The joint odd parity implies that the random pair $(X_1, W)$ is jointly symmetric under simultaneous sign reversal, i.e. the joint distribution of $(X_1, W)$ is identical to that of $(-X_1, -W)$, so we can interchange this pair. Furthermore, $\text{Var}(-A)=\text{Var}(A)$ for any random variable $A$. Applied to our case:

$$\text{Var}(X_1|W>0) = \text{Var}(-X_1|-W>0) = \text{Var}(-X_1|W<0) = \text{Var}(X_1|W<0)$$

which completes the proof. □

**Proposition 6**: *Let $\boldsymbol{S}_1=(S_{1,1},\ldots,S_{1,N})^T \sim \mathcal{N}(\mathbf{0},\mathbf{I}_N)$ and $\boldsymbol{S}_2=(S_{2,1},\ldots,S_{2,N})^T \sim \mathcal{N}(\mathbf{0},\mathbf{I}_N)$ be independent standard normal random vectors. Define $X_1=\boldsymbol{w}^T\boldsymbol{S}_1$ and $X_2=\boldsymbol{w}^T\boldsymbol{S}_2$ for a fixed, normalized template $\boldsymbol{w}\in\mathbb{R}^N$ with $\|\boldsymbol{w}\|_2=1$. Define $Z_1$, $Z_2$, and $W$ as in Proposition 5. We have:*

$$\sum_{i=1}^{N} \text{Var}(S_{1,i}|W<0) - \sum_{i=1}^{N} \text{Var}(S_{1,i}|W>0) = 0$$

*Contextualization*: Proposition 6 extends Proposition 5 to the multivariate case of an input stimulus specified by vector $\boldsymbol{S}$ in place of the single-pixel stimulus $X$.

*Proof.* We mirror the connection between Proposition 2 and Proposition 1: the same logic applies, in that decision variable $W$ depends only on $\tilde{S}_{1,1}$ and $\tilde{S}_{2,1}$, and is completely independent of the remaining components of vectors $\tilde{\boldsymbol{S}}_1$ and $\tilde{\boldsymbol{S}}_2$. $\square$

#### 5.2 Computer simulations

To confirm and extend the analytical results presented in Section 5.1, we performed computer simulations for stimulus SNR=0 and SNR=2 (in the human experiments we additionally tested SNR=4, but simulated results for SNR=2 and SNR=4 are very similar, so we only report those for SNR=2 here). At SNR=2, the distinction between target-present and target-absent PFs becomes relevant, so we plot them separately in **Figure S5** (red traces for target-present, black traces for target-absent).

##### 5.2.1 Linear/quadratic transducers (LN/energy)

**Figure S5B**,**D** demonstrate the absence of second-order PF modulations (consistent with theoretical expectations, see Section 5.1.1) for a simulated LN model with front-end filter shaped like the traces in **Figure S5A** (the same outcome is obtained for any choice of filter shape). The LN architecture also predicts identical target-present and target-absent first-order PFs [24, 30], as borne out by the simulations (see overlapping red/black traces in **Figure S5A**,**C**). These characteristics are inconsistent with the human measurements at both low (**Figure S5Q–T**) and high contrasts (**Figure S5U–X**).

A basic implementation of the energy model, in which the output of the front-end filter is simply squared [16], produces featureless first-order PFs for SNR=0 (**Figure S5E**), consistent with theoretical expectations (see Section 5.1.2) and inconsistent with human measurements (e.g. **Figure S5U**). At positive SNR, however, clear first-order PF modulations appear (**Figure S5G**) that share similarities with the human counterpart (**Figure S5T**,**W**). Second-order PFs present clear modulations at both SNR levels, consistent with theoretical expectations [24]. Although this simple model does not capture all aspects of the experimental results, it replicates several features of the measured PFs and may therefore serve as a useful building block for constructing more complex architectures (see [7] for closely related examples) that may capture additional characteristics of the measurements reported in this study.

##### 5.2.2 PTM and divisive normalization

We implemented PTM as per Propositions 1–2 ($\gamma=1$). The front-end filter was shaped like the traces in **Figure S5I**, and the function controlling the intensity of multiplicative noise simply applied squaring to the output of the front-end filter [17]. We did not apply additive noise because this component bears no impact on the overall shape of PF estimates (see Corollary 1), except for rendering the simulations less reliable.

Based on the analytical results in Section 5.1.3 (in particular Corollary 3 and Proposition 5) and on prior literature [17], we expect this variant of PTM to behave similarly to the divisive normalization model. The latter is implemented here in line with standard formulations [33] (see also Proposition 5): the output of the front-end filter is divided by a normalizing term that involves squaring said filter output, adding Gaussian noise to it, and adding constant $k$. Consistent with theoretical expectations, our simulations produce nearly identical results for these two modeling frameworks (compare **Figure S5I–L** for PTM with **Figure S5M–P** for gain control via divisive normalization).

The analytical results in Sections 5.1.3 and 5.1.5 predict featureless second-order PFs at SNR=0, as confirmed by our simulations (**Figure S5J**,**N**). At SNR>0, second-order PFs present negative diagonal modulations (**Figure S5L**,**P**) that are inconsistent with the human measurements (**Figure S5T**,**X**). A similar outcome is expected for PTM at SNR=0 when multiplicative noise is parameterized by a monotonically increasing transducer (see Proposition 1), a result we explore in greater detail in Section 5.2.3 below.

Although partly disconnected from the theoretical analysis presented in Section 5.1, it is noteworthy that the first-order PFs produced by PTM/gain-control at SNR>0 are entirely inconsistent with those measured from humans. More specifically, target-present PFs (red traces in **Figure S5K**,**O**) are substantially reduced in amplitude compared with target-absent PFs (black traces), which runs contrary to the pattern observed in humans (**Figure S5S**,**W**). We observed similar failures to replicate human behavior when implementing various parameterizations of a publicly available extended normalization model [34].

We also simulated a contrast-based version of PTM consistent with all formulations of this model [17, 26, 27] by computing RMS contrast [31] of the point-by-point multiplication between input stimulus and template vector (rather than summing across this vector to perform template-matching). We did not apply exponentiation by $\gamma$ [26,27] because it bears no impact on the primary failure of this model (see Proposition 4), which is represented by a featureless first-order PF (inset to **Figure S5I**). This result is incompatible with the clearly structured first-order PFs observed in humans (**Figure S5U**; see also **Figure 1L**,**N**).

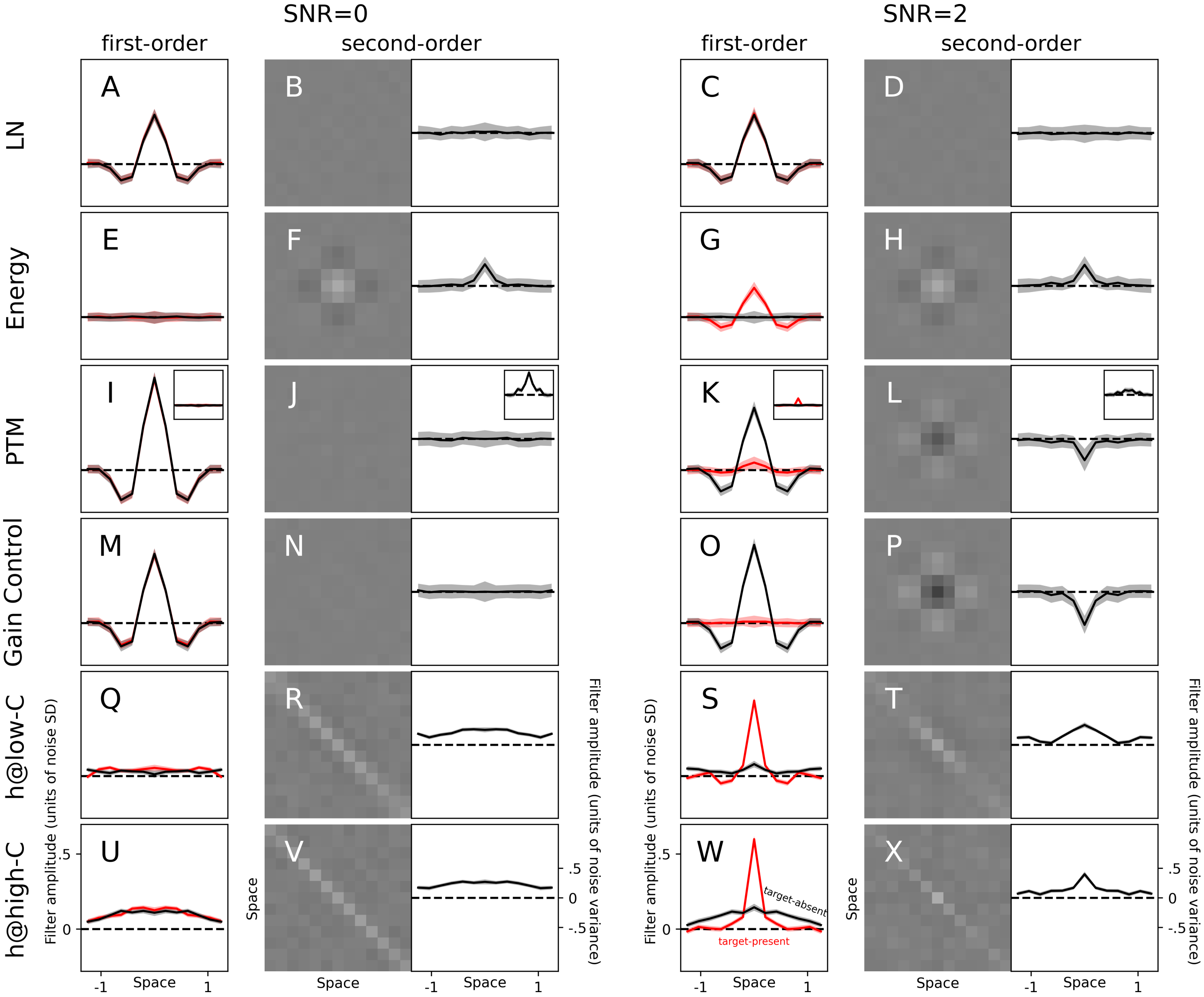


**Figure S5: Simulated PFs for canonical models.** Top row shows first-order/second-order perceptual filters (PFs) at SNR=0 (**A**/**B**) and SNR=2 (**C**/**D**) for the linear-nonlinear (LN) model (template-matching). First-order PFs are shown separately for target-present (red trace) and target-absent noise fields (black trace). Second-order PF is shown in its full (covariance) form (**B**) and its diagonal (variance) form (trace immediately to the right of **B**). Subsequent rows show equivalent results for vanilla implementations of the energy model (**E–H**), PTM [17] (**I–L**), and gain control (**M–P**). Insets to **I–L** show equivalent results for PTM when template output is computed as RMS contrast. Two bottom rows show corresponding human data at low (**Q–T**) and high contrasts (**U–X**). Shaded regions show $\pm 1$ SD across iterations in **A–P**, and $\pm 1$ SEM in **Q–X**. Ordinates are scaled equally across models/data, as specified by the numerical labels in **U–X**.

##### 5.2.3 Second-order PFs for arbitrary PTM parameterizations

Section 5.1.3 demonstrates that, for SNR=0, the increasing/decreasing trend of the transducer function $g$ that parameterizes multiplicative noise within PTM maps to specific polarities of diagonal modulations within second-order PFs: when $g$ is monotonically increasing, said modulations are negative (Proposition 1); when it is monotonically decreasing, they are positive (Corollary 2); when $g$ is an even function, second-order PFs are featureless (Corollary 3). These analytical predictions extend to arbitrary specifications of the front-end filter (Proposition 2). Below we confirm the analytical results with computer simulations, and further leverage the simulated observers to explore the SNR>0 regime (which we did not study analytically). These simulations/analyses focus on second-order PFs because they pertain to the case $\gamma \in 2\mathbb{Z}^{+}_{(2)}+1$ (Section 5.1.3), for which first-order PFs are structured (consistent with human data). We do not simulate other $\gamma$ specifications because they produce featureless first-order PFs (inconsistent with human data; see Section 5.1.4).

**5.2.3.1 Noise-only input stimuli (SNR=0)** To validate the analytical predictions obtained for SNR=0 with computer simulations, we start by modifying the front-end template and multiplicative noise transducer adopted for the PTM simulations in **Figure S5I–L**. The template used in those simulations is reproduced in **Figure S6B** (black trace). When $g$ (function specifying the intensity of multiplicative noise) is even-symmetric (black trace in **Figure S6A**), as in the simulations shown in **Figure S5I–L**, the simulated sum of diagonal modulations across second-order PFs is centered around 0 (black histogram in **Figure S6C**): this corresponds to featureless second-order PFs, in line with the results presented in **Figure S5J** (and with Corollary 3). When $g$ is monotonically increasing (red trace in **Figure S6A**), second-order PF modulations are negative (red histogram in **Figure S6C**), consistent with Proposition 1. When $g$ is flipped around the x axis to become monotonically decreasing (green trace in **Figure S6A**), second-order PF modulations are positive (green histogram in **Figure S6C**), consistent with Corollary 2. Replacing the template with a modified lowpass version (gray trace in **Figure S6B**) bears no impact on the resulting second-order PF modulations: light-colored histograms align with corresponding dark-colored histograms in **Figure S6C**. When template amplitude is inverted (**Figure S6F**), there is no impact on second-order PF modulations (compare **Figure S6G** with **Figure S6C**).

The above results indicate that template shape plays little role in determining second-order PF structure: the primary determinant of said structure is the trend that characterizes $g$, which maps transparently from increasing/decreasing/even to negative/positive/featureless (as coded by red/green/black in the transition from **Figure S6A** to **Figure S6C**). To further generalize these observations and confirm the predictions of Proposition 2 (which applies to arbitrary specifications of $\mathbf{w}$), we allowed for the template to take any random shape by drawing each template value from a Gaussian distribution (example traces are shown in **Figure S6J**). Furthermore, because Proposition 1 (with its Corollaries) does not impose specific requirements on $g$ except for monotonic behavior (or even function), we randomly generated different transducer functions (example traces in **Figure S6I**; see caption for details on the procedure adopted to generate these functions). The results confirm those obtained with hand-picked templates (compare **Figure S6K** with **C**,**G**), with the only difference that the effects are smaller (compare range of x axis) and distribution spread is larger: this is unsurprising, given the larger random component introduced by arbitrary specifications of template/$g$ shapes.

###### 5.2.3.2 Inclusion of target signal (SNR>0)

The addition of a target signal causes non-trivial changes to the pattern of results described above for SNR=0. When SNR>0, symmetric $g$ functions produce modulated (as opposed to featureless) second-order PFs, with the sign of the modulation dependent upon choice of template shape (more specifically, template polarity with respect to the target signal). This is demonstrated by the black histograms in **Figure S6D**,**H**, which are shifted to negative values (**D**) for positive-polarity templates (**Figure S6B**), and to positive values (**H**) for negative-polarity templates. In this context, positive/negative template polarity should be intended in the sense of polarity alignment with the target signal: because the latter is positive (bright bar at the center), a positive-polarity template responds positively to the target, while a negative-polarity template responds negatively. This means that the templates in **Figure S6F** produce negative sensitivity ($d'$) values. The above shifts are not visible for simulations with random templates (**Figure S6L**), because these simulations encompass both template polarities.

###### 5.2.3.3 Incompatibility with human PFs

As already noted with relation to SNR=0, human PFs for this regime present clear positive modulations of both first-order and second-order PFs (**Figure 1L–O**). These empirical results are incompatible with any formulation of PTM, regardless of filter shape and choice of $g$ transducer, except for a monotonically decreasing transducer (green elements in **Figure S6A**,**C–D**,**E**,**G–H**,**I**,**K–L**). Such a specification for $g$ corresponds to a “paradoxical” form of multiplicative noise, in which the intensity of this noise source scales *inversely* with the output of the front-end template. There is no provision for this type of multiplicative noise, neither in the PTM formulation[1] ($\gamma$ is consistently positive throughout [17, 21, 28]) nor in any application of this notion within/outwith visual neuroscience [29, 35]. It must therefore be excluded as a viable formulation for accommodating the human measurements within PTM.

If we temporarily ignore the human data collected at SNR=0 and focus exclusively on the SNR>0 regime, PTM can be made to generate positive second-order PF modulations (black histograms in **Figure S6H**) by selecting symmetric $g$ functions and front-end templates with negative polarity (**Figure S6F**). This configuration, however, inevitably causes glaring inconsistencies with the human data: simulated first-order PFs, which reflect the shape of the front-end

[1] “Multiplicative noise is a natural way of characterizing tasks in which, for example, perceived sensory variability, or perceived differences, are proportional to signal strength (Weber-law situations). Multiplicative noise is an independent noise source whose magnitude is a function of the contrast in the external stimulus, as processed through the perceptual template. Independent multiplicative noise is modeled as a gaussian random variable with mean 0 and standard deviation of $N_1$, multiplied by some measure of the output amplitude of the perceptual template. The measure of output amplitude of the perceptual template reflects the total contrast (power) ($||.||^2$) of the signal and the external noise, possibly raised to a power $\gamma$ in order to account for saturating or compressive nonlinearities.” (from [17], page 1186)

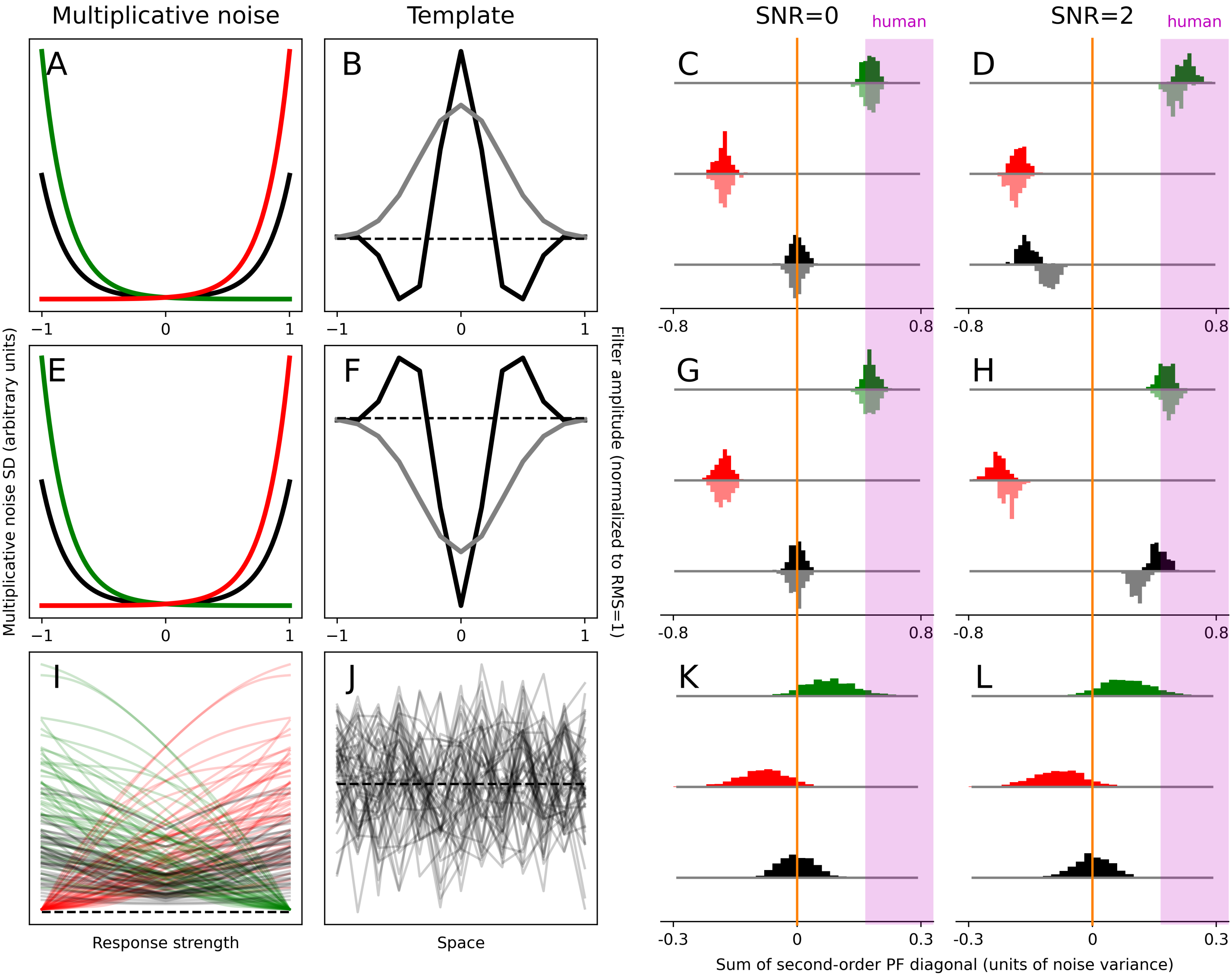


**Figure S6: Simulated second-order PF (diagonal modulations) for arbitrary PTM parameterizations.** Top row plots results for PTM models with templates specified by black/gray traces in **B**, and multiplicative noise source modulated by transducers in **A**. Each simulated second-order PF is projected to a scalar by summing modulations across the diagonal; **C–D** plot distributions for this metric at SNR=0 (**C**) and SNR=2 (**D**), color-coded with reference to the characteristic of the noise transducer (red for positive monotonic, green for negative monotonic, black for symmetric around 0) and template shape (saturated colors for black template in **B**, light colors for gray template). Traces in **A** plot $e^{x}$ (red), $e^{-x}$ (green), $e^{|x|}$ (black). **E–H** plot equivalent results for polarity-inverted templates (**F**), **I–K** for arbitrarily specified transducer/template. Templates in **J** (representative subset shown) were generated by assigning independent random values from a Gaussian distribution to individual elements of the template. To ensure that different random choices of filter shape produced comparable output energy, they were normalized to RMS=1 (choice not critical, merely adopted for uniformity across simulations). Randomly generated transducers in **I** were specified by building their rate of growth (derivative of $g$) in log-space. We combined a baseline trend, which dictates whether the function accelerates or decelerates, with local Gaussian “bumps” that speed up or slow down the growth at specific points in the domain. Because we model the derivative using an exponential, the slope is guaranteed to be positive everywhere, forcing the function to be strictly monotonic. We then integrate this derivative using the error function, and anchor the curve so that its minimum output value is positive (it is meaningless for $g$ to return negative values, as it specifies a standard deviation). This procedure makes it possible to sample a rich variety of shapes such as S-curves, plateaus, saturating growth, and exponential surges, without ever violating positivity or monotonicity. Once a random monotonically increasing function was generated (any red trace in **I**), a corresponding monotonically decreasing function was obtained by simply flipping the original function across the x axis (green trace), and a corresponding symmetric function was obtained by mirror-reflecting the right-hand side of the function (black trace). We ran 100 simulations for each choice of template and transducer function in **A–H**, and 1K simulations for **I–L**. Each simulation consisted of 100K trials. Magenta shaded region is meant to indicate that human values for the metric are positive (actual values are >1.5 and therefore fall outside the range spanned by the abscissa).

template, display inverted shape with respect to the human counterparts, and simulated performance is below chance (negative sensitivity). These outcomes cannot be reconciled with the human results.
